# Errors improve frequency discrimination accuracy in mice

**DOI:** 10.64898/2026.12.11.773336

**Authors:** Anh Nguyen, Raphael Steinfeld, Mauro Fernandes, Alfonso Renart

**Affiliations:** Champalimaud Research, Champalimaud Centre for the Unknown, 1400-038 Lisbon, Portugal

## Abstract

During psychophysical tasks, human and animal subjects adapt their behavior after errors, which is typically interpreted as reflecting adjustments in cognitive control. Whereas slowing down of responses after errors is almost universally observed, there are conflicting reports on the effect that an error will have on the accuracy of the subsequent trial. Here we studied this problem using a large dataset of mice performing a frequency discrimination task. We found that mice are consistently more accurate after errors, although failure to take into account slow variations in accuracy obscures this effect. Within a session, mice alternate between epochs of high performance and epochs where responses are biased. We find that, across all epochs, errors lead to an improvement in accuracy through increased attention to the stimulus on the next trial. In addition, during biased states only, accuracy improvements are also the result of a reduced tendency to repeat the previous response. Surprisingly, optogenetic inactivations revealed that silencing of the auditory cortex during a trial impairs accuracy improvements in the subsequent trial, suggesting that the auditory cortex is involved in the process of error registration.

## Introduction

What are the behavioral consequences of errors? One can distinguish two broad classes of responses to error. First, errors can result in learning. In general, under policy uncertainty, negative outcomes should lead to policy modifications [1]. Alternatively, errors may signal insufficient allocation of resources to an already effective policy. In this situation, errors trigger cognitive control to arbitrate between established policies in order to improve future outcomes [2–6]. In perceptual decision making, the adaptive role of policy updating depends on the specifics of the task. When the categorization boundary is arbitrary and has no particular meaning for the subject, as in the case of, e.g., a frequency [7–9] or an olfactory [10] discrimination task, agents are expected to update their policy depending on previous outcome, as outcomes provide information about the validity of the currently used categorization boundary [11, 12]. When the categorization boundary is hardwired [13], an agent who understands the task should expect frequent errors even under the optimal policy and should not update the map between stimuli and actions [6]. Even if this is the case, though, errors might lead to behavioral adaptations through adjustments in control.

The most salient control-related behavioral adaptation in response to errors is the prolonged latency of response time (post-error slowing - PES). Post-error slowing is very consistently observed across a range of different tasks and species [14–19]. Several theoretical accounts have been proposed to explain the functional purpose of PES. For example, according to the conflict monitoring theory [2], PES is explained in terms of a decrease in baseline activation, which is predicted by activity in the performance monitoring network that potentially leads to longer response time for higher accuracy - a shift in the speed-accuracy tradeoff curve. Similar effects are predicted by other models [20]. Thus, normatively, one would expect increases in RT in response to errors to be accompanied by improvements in accuracy. In other words, making an error in a trial would make it more likely that the next trial was correct (post-error improvement in accuracy - PEIA). However, the evidence regarding post-error increases in accuracy is conflicting, with multiple studies showing increases, decreases, or no changes in accuracy after errors across a range of different tasks and species [8, 21–34].

We recently found that mice are more accurate after errors during a frequency discrimination task [8]. Moreover, errors gated the effect of spontaneous cortical state fluctuations on performance. The dynamics of spontaneous activity in cortical circuits is strongly state dependent [35–37]. It has been consistently found that sensory neurons represent stimuli more accurately during desynchronized states [38–41], suggesting that mice should be more accurate when stimuli arrive on a desynchronized baseline. Interestingly, we found that mice were indeed more accurate in trials in which the baseline spontaneous activity in the auditory cortex at stimulus onset was more desynchronized, but only if the previous trial was an error. This led to the hypothesis that perhaps errors reconfigure the neural pathway supporting task performance, with the auditory cortex becoming more important in post-error trials.

In our current study we set out to answer two questions. First, given previously reported inconsistencies, we asked whether post-error increases in accuracy were a robust property of auditory discrimination in mice. To do this, we trained more than twenty mice to perform a two-alternative forced-choice (2AFC) frequency discrimination task and then used this large dataset to explore their outcome-related behavioral adaptations. Second, we set out to test the hypothesis put forth in [8] – by examining whether the effects of optogenetic inactivations of the auditory cortex were modulated by previous outcome – and, more generally, to clarify the relationship between outcome-related adaptations in auditory discrimination and auditory cortical activity.

### A large behavioral dataset of frequency discrimination in head-fixed mice

Head-fixed mice were trained in a 2AFC frequency discrimination task (Figure 1 a). After a random inter-trial-interval (ITI), mice had to withhold licking for 1 s in order to initiate a trial. In the task, pure tones of frequencies higher or lower than the category threshold (13.7 kHz) were presented for 150 ms and mice had to report their decisions by licking within a 1 s response window to either the left or right spout in front of them. For each mouse, we refer to a licking response as High (Low) if it corresponded to a lick on the spout that would be treated as correct if the tone had higher (lower) frequencies than the threshold. The mapping from sound frequency to the correct left or right spout was counterbalanced across mice. Correct responses triggered a water reward, while an incorrect response resulted in a time punishment that added to the ITI (Methods). Stimulus difficulty was gradually increased by narrowing the stimulus distribution closer to the category threshold until the easiest stimulus were 0.6 octave away. The average performance of mice in each session was 80 % correct Figure 1 b,c). Reaction time (RT) distributions in the task have the typical right-skewed shape associated with accumulation of evidence, although they sometimes display a tendency towards bimodality (Figure 1 d). This is most likely due to licking events where mice fail to touch the spout in their first attempt [42]. The tachometric function (accuracy conditional on RT) can be used to reveal when and how quickly the auditory evidence shapes the decisions of the mice [43]. For our mice, it is initially flat, rising quickly around 80 ms, peaking at 123 ms on average, and then mildly decaying (Figure 1 e).

**Figure 1:**
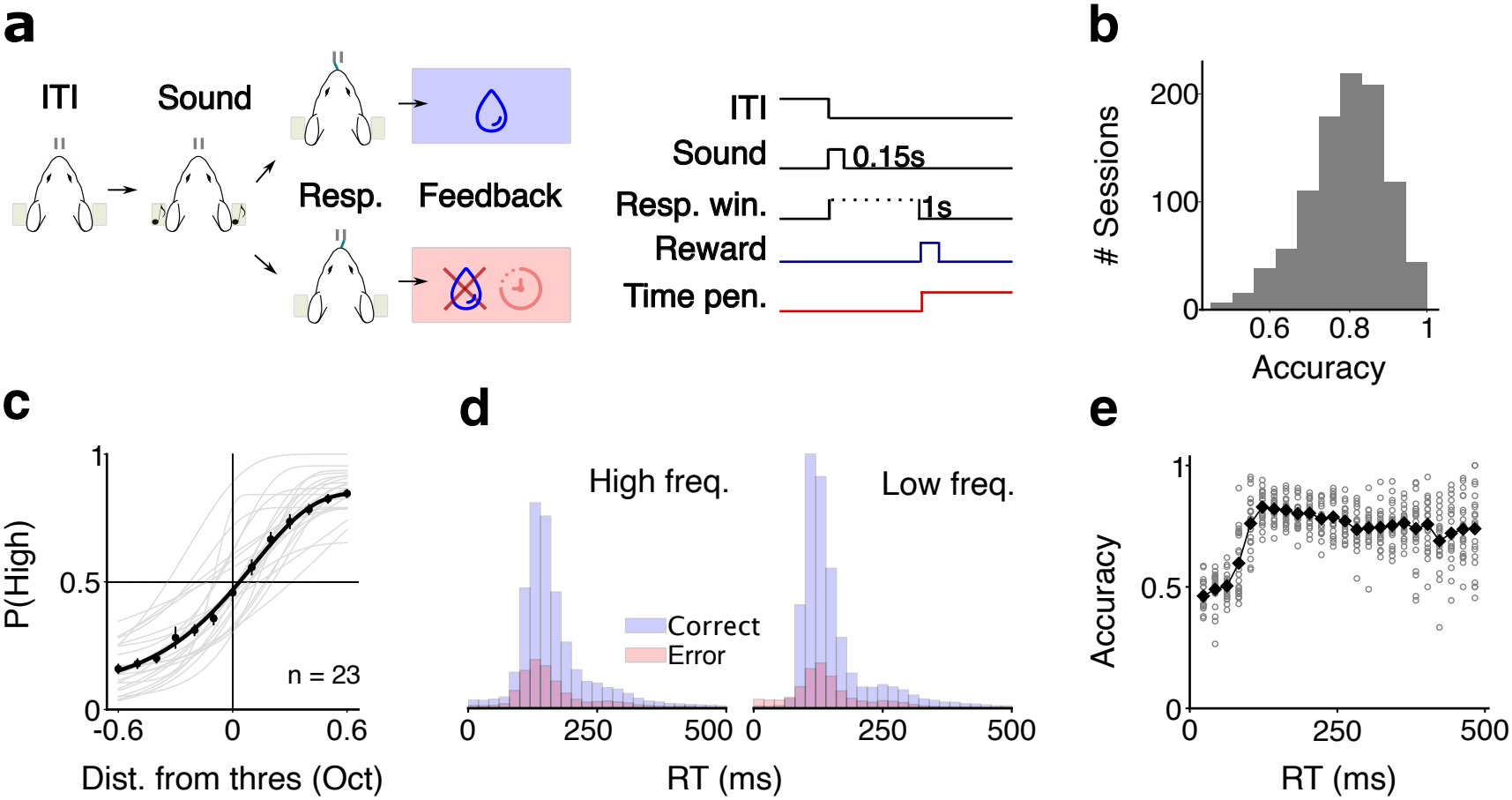
Frequency discrimination in head-fixed mice. **(a)** Schematic of task structure and temporal sequence of events. **(b)** Distribution of accuracy (per session) across all sessions and mice. **(c)** Discrimination performance. Gray lines are Weilbull fits of the psychometric function for each mouse. Black circles represent the proportion of High reports for a given sound, on average across mice (vertical bar represents standard error of the mean). Solid curve is a Weilbull fit. **(d)** Reaction time distribution in High frequency trials (left) and Low frequency trials (right), conditioned on outcome (blue - correct, red - error). **(e)** Accuracy conditional on reaction time (tachometric function). Gray circles individual mice. Black symbols are the average across mice.)

Overall, we collected data from 23 mice on 993 sessions (43 sessions per animal on average), with about 187±65 trials per session. This large dataset, containing 185305 trials, provided us with the opportunity to characterize in detail the behavior of the mice with high statistical power.

### Mice discriminate frequency more accurately after errors

We first looked at the outcome-dependence of RT by computing, for each mice, the average RT across all trials following an error (post failure trials, or pFail) and comparing it to the average RT across all trials following a correct response (pCorrect). Consistent with a large body of previous work, mice consistently slowed down after errors (Figure 2.a, left; p <0.001, signrank test) [16–19]. However, when we repeated the same analysis to examine the outcome dependence of discrimination accuracy, we saw no consistent different between pFail and pCorrect trials across the cohort of mice (Figure 2.a, right; p*>* 0.05, signrank test). A similar lack of improvement in accuracy, when measured this way, has previously been reported [33, 34]. This result, however, contrasted with the behavior of the same mice when examined at the single-session level. For instance, Figure 2.b shows the behavior of a mouse which, on average, had slightly worst performance after errors. Performance within each session was variable, but, within each session, this mouse was clearly more accurate after errors (p <0.001, signrank test) on average.

**Figure 2:**
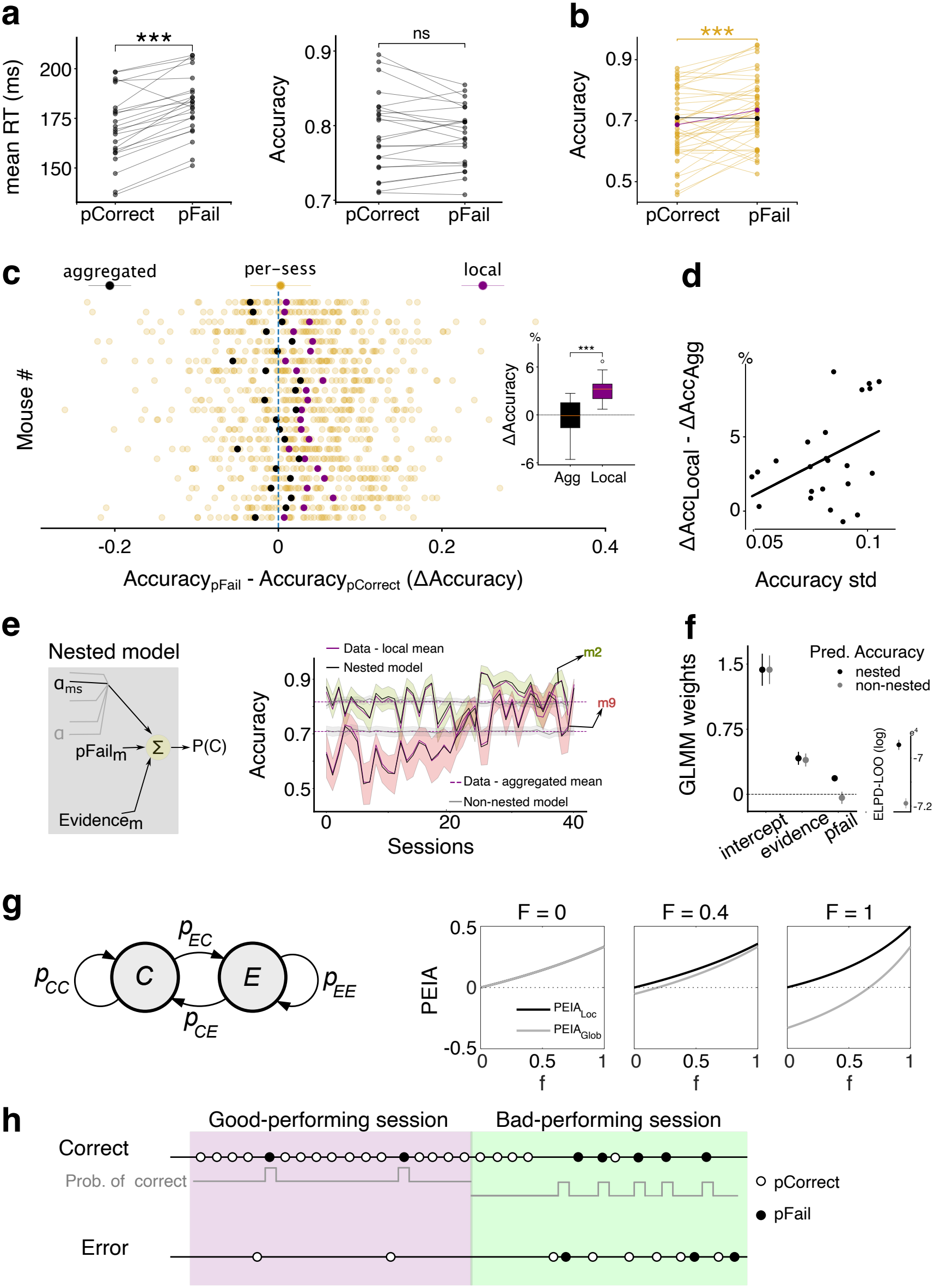
An account of PEIA in head-fixed mice performing frequency discrimination. **(a)** Comparison of mean reaction time (RT) (Left) and accuracy (Right) between post-error and post-correct trials per mouse. **(b)** Comparison of accuracy between post-error and post-correct trials in an example mouse. Yellow lines are session-level values, purple dots are the means of the yellow dots, while black dots represent aggregated means across trials. **(c)** Scatter plot showing the difference in accuracy between post-error and post-correct trials for each session (yellow), mean of all sessions (termed local, purple), and the aggregated mean (black) per mouse (rows). Inset - aggregated means and local means are statistically significantly different (p <0.001 Wilcoxon signed-rank test). **(d)** Correlation between the difference in ΔAccuracy between local and aggregated means and standard deviation of accuracy across sessions (Pearson’s *r* = 0.41, *p* <0.05). **(e)** GLMM analyses explaining choice accuracy. Left - Schematics of the nested GLMM’s random effect structure (subindex m means mouse, subindex ms means sessions s belonging to the specific mouse m). Right - Model predictions for 2 example animals (m2 - green, m9 - red) from the nested model, which traces the average accuracy per session (black line - model’s prediction, purple line - data, shaded region is the highest density interval - HDI; Methods), as well as the non-nested model which traces aggregated mean. **(f)** - GLMM weights of fixed effect coefficients for the nested (black) and non-nested (grey) models predicting accuracy. Right inset - Model comparison between the 2 models (Expected log-predicted density (Methods) - the higher the better the model). **(g)** The importance of per-session analysis in quantifying PEIA. Left - 2-state Markov Chain. Each state corresponds to an outcome, correct or error, and the diagram shows the transition probabilities determining the likelihood of obtaining an outcome in the current trial given the outcome in the previous trial. Right - Results from the statistical model. Each pannel shows the PEIA_Local_ (black) and PEIA_Global_ (gray) as a function of the fractional increase in accuracy after errors *f* for a different value of the difference in accuracy in each of the two sessions quantified by the parameter *F* . In these plots the overall probability of correct is *P*_*C*_ = 0.75. **(h)** Schematic of 2 example sessions with different average performance giving rise to the paradoxical effect.

This result was representative of the full cohort of mice, with all animals being more accurate after errors when the outcome dependence was computed within each session and then averaged across sessions (Figure 2.c), which produced a significant PEIA at the group level (p <0.001, two-tailed paired t-test) (Figure 2.c Inset). Overall variability in accuracy across sessions is important for the difference in PEIA observed when calculated within sessions or ignoring session identity, as evident from the positive correlation, across mice, between this difference in PEIA and the variability in accuracy across sessions (Figure 2.d; p <0.05, Wald test).

Similar results were obtained using generalized linear mixed models (GLMMs) to assess the predictive power of previous outcome on discrimination accuracy. In these models, we predicted the outcome on each trial (correct or error) using strength of evidence (i.e., frequency distance in octaves from the categorization threshold) and the outcome of the previous trial (coded as a binary regressor pFail equal to 1 (0) if the previous trial was an error (correct)) as predictors. In order to examine the within-session effects just described, we compared a model where we used mouse identity as a random offset, with another model where session identity was also a random effect nested within mouse (Figure 2 e, left). The nested model captures variations in accuracy both across mice and across sessions for each mouse (Figure 2 e, right). Although the intercept and evidence predictors from the two models were comparable, there was a large difference in the weight of the pFail predictor. Specifically, in the non-nested model, the pFail predictor had no predictive power on choice accuracy (Mean = -0.042, 94% HDI [-0.112, 0.028]) (Figure 2 f), whereas in the nested model the weight of the pFail predictor was very clearly positive (Mean = 0.188, 94% HDI [0.153, 0.225]) and had a magnitude which was roughly half of that of the weight measuring the effect of the strength of sensory evidence. Moreover, the nested model outperformed its non-nested counterpart in terms of predictive accuracy (Figure 2 f - Inset). Thus, a model that accounted for within-session fluctuations in accuracy described the mice’s performance better, and provided strong evidence that mice discriminate frequency more accurately after errors.

In addition to affecting the probability of a correct response in the next trial, errors could also affect the probability that a response was produced at all [33]. We assessed this possibility by computing the fraction of ‘skipped’ responses after correct and error trials in each session, and then averaging them across sessions, like in Figure 2 b. This revealed that there was no significant difference in skip probability as a function of outcome (Supplementary Figure 1). Thus, in our task, errors do not seem to signal changes in engagement. Another factor which has been shown to modulate the effect of previous outcome on performance in the current trial is the time interval between trials, with short intervals decreasing or even reversing the beneficial effect of errors [44, 45] (but see [46]). We investigated this issue using a GLMM to predict accuracy in the current trial, using the strength of evidence and inter-trial interval (ITI) as regressors. When running the model on all trials independently of previous outcome, the weight corresponding to the ITI regressor had a moderate but clearly significant positive magnitude (Supplementary Figure 2; Mean = 0.074, 94% HDI [0.059, 0.089] black dot), which is expected because errors tend to have longer ITIs due to the penalty time. Interestingly, when we run the model separately after correct and after error trials, we find that the ITI weight is still positive and significant, but only after correct trials (Supplementary Figure 2; Mean = 0.055 , 94% HDI [0.039, 0.071] blue and Mean = -0.012 , 94% HDI [-0.039, 0.013] red). These results suggest that, in our task, longer ITIs initially promote accuracy in the next trial, but that this effect saturates.

Why is it necessary to compute differences in accuracy between pFail and pCorrect trials within sessions first in order to reveal the true effect of outcome on accuracy? To understand this phenomenon, we developed a simple statistical model. The model is a two state Markov chain where each state corresponds to the two possible outcomes (Figure 2 g, left; Supplementary Notes). The simplest case is to just consider two sessions. There is a baseline probability of being in the correct state across the two sessions, and a normalized parameter *F* which measures how much this probability varies across the two sessions (with *F* = 0 meaning no change, and *F* = 1 meaning the maximal change consistent with the baseline probability). We also assume that the probility of arriving at the correct state from the error state is always larger than the probability of staying in the correct state, which will result in PEIA. The magnitude of PEIA is controlled by another normalized parameter *f* (which we assume to be the same for both sessions) such that, when *f* = 0 there is no PEIA and when *f* = 1 the probability of being correct after an error is one. One can then calculate PEIA in this model disregarding session information, or conditional on each session first, and then on average across sessions. The results show that, as the session heterogeneity *F* increases, the value of PEIA obtained using the two methods diverges. While the local method always leads to a positive PEIA, the global method can be negative, zero or positive depending on the relative values of *F* and *f* (Figure 2 g, right). Thus, a local increase in the probability of making a correct discrimination after an error (relative to a correct trial) together with overall differences in accuracy across sessions are sufficient to explain the data we observed.

This phenomenon is an example of Simpson’s paradox in statistics, where a particular conditional trend (in our case, PEIA) can be reversed if computed unconditionally [47]. Intuitively, when the overall probability of being correct is sufficiently different across sessions, most errors will be found on bad performing sessions where the probability of making a subsequent correct choice will be smaller than in the good performing sessions. This can lead to a zero, or negative, PEIA when ignoring session identity even if, within each session, pFail trials are more accurate than pCorrect ones, as shown schematically in Figure 2 h. These results suggest that failure of conditioning might have contributed some negative findings on PEIA in the literature [33, 34].

### Post error improvements in accuracy result from increased reliance on the sensory stimulus

Improvements in accuracy after an error could have two different origins: It could be that mice attend more to the stimulus after an error, which would be reflected in an increased psychometric slope (Figure 3a, top). Alternatively, it could be that errors result in a reduction of sequential dependencies [48]. Mice tend to repeat choices in psychophysical tasks [8, 49–51] and, in principle, if errors diminished the influence of previous choices on the current one, this could translate into an overall improvement in accuracy (Figure 3a, bottom). Such ‘reset’ of sequential dependencies by errors has been observed in rats [52]. Our mice showed a clear tendency to repeat choices (Figure 3b), regardless of outcome (Supplementary Figure 3.a). Thus, both increased reliance on the stimulus and a decreased tendency to repeat choices after errors might contribute to the increases in accuracy that we observed.

**Figure 3:**
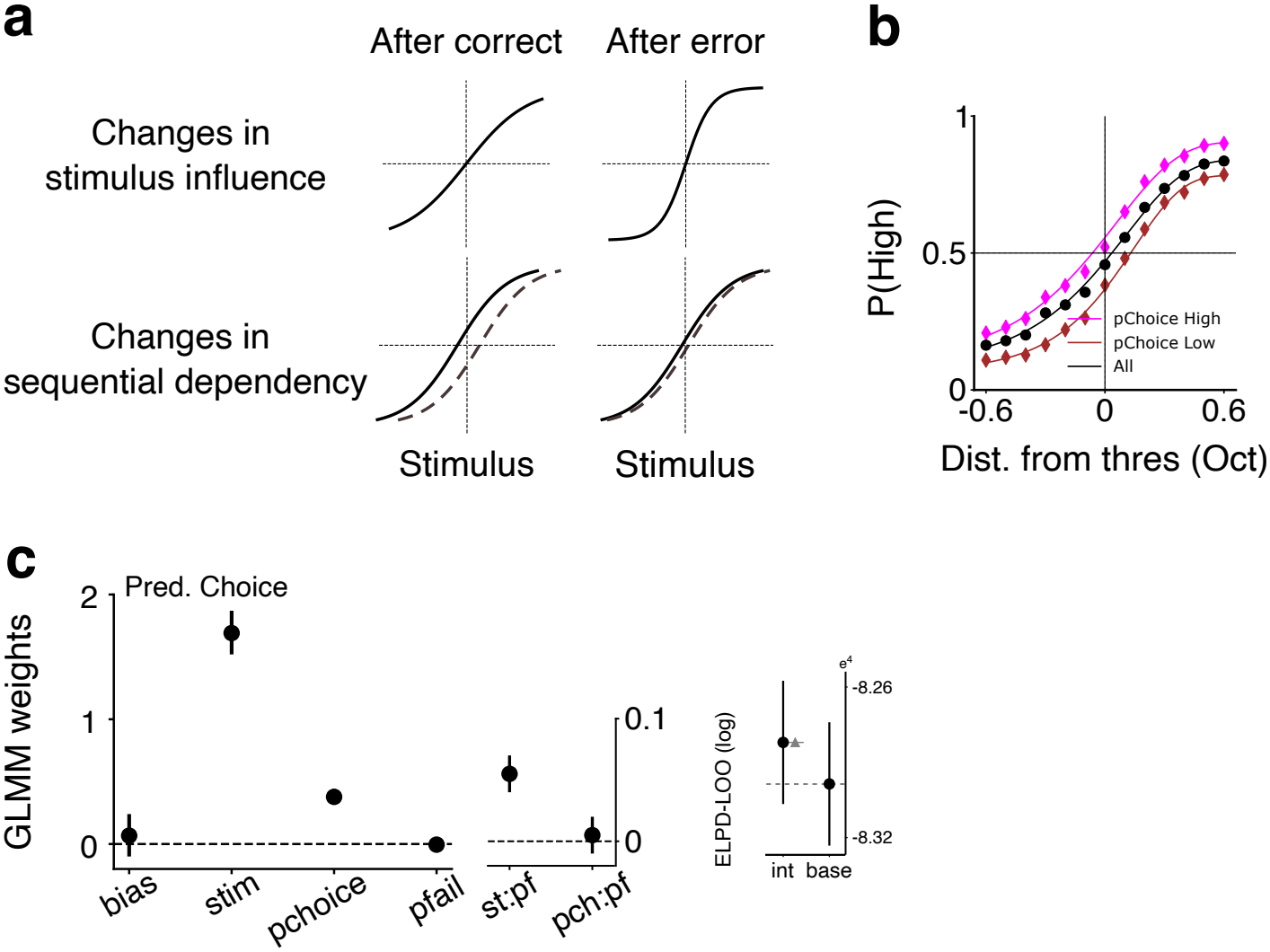
Errors increase stimulus reliance. **(a)** Schematics of how outcome induces changes in animals’ behavior demonstrated via changes in psychometric curves. **(b)** Psychometrics curves fitted on data segregated by previous choice High (magenta) or Low (brown). Choice history-dependent effect causes the curves to shift depending on the direction of the past choice. **(c)** GLMM weights of the GLMM predicting choice. Inset - Model comparison between the displayed model (int.) and another model without the interaction terms (base).

In order to examine the relative contribution of these two different sources of accuracy improvement, we run a GLMM (with the same nested random effect structure as in Figure 2 f; Methods) but this time predicting the High/Low choice in each trial, not whether the response was correct. When predicting choice, PEIA can be evaluated through the contribution of two different interaction terms. An interaction between the previous outcome predictor pFail and the stimulus difficulty (of the same sign) reflects increased attention, whereas an interaction between previous outcome and previous choice (of the opposite sign) reflects a reduction in sequential dependencies. The results showed, first, no main effect of previous outcome on choice (Mean = 0.005, 94% HDI = [-0.04, 0.05]; Figure 3 c, left), confirming that errors do not bias responses towards the Low or High spout. Regarding the interaction terms, only the interaction term with the stimulus is non zero (Mean = 0.05, 94% HDI [0.038, 0.073]) whereas previous outcome does not modulate the influence of previous choice on aggregate (Mean = 0.004, 94% HDI [-0.022, 0.013]; Figure 3 c, left). A model comparison analysis showed a significant improvement in predictive power of this model relative to a model without previous outcome and its interactions (Figure 3 c, right; Difference in mean ELPD values between interaction and base model = 165.46, *p* <0.001). These results suggest that the choices of the mice depend more strongly on the auditory stimulus after errors, which results in increased discrimination performance.

### Mice rely on outcome feedback for error registration

The previous results show that our mice tend to be more accurate after errors, but what exactly is the signal that drives this change in behavior? Errors in our task have two types of ‘external’ consequences: they prevent the delivery of reward, and they produce a time penalty. Are mice exclusively relying on these external signals to drive the behavioral changes that take place after an error trial, or is there also a meta-cognitive component whereby they know that they have made an error even in the absence of external feedback? To explore these questions, we exposed 10 mice to an outcome manipulation (OM) phase of task performance where we altered the feedback in correct trials only in a small fraction of the trials, resulting in 3 new types of OM trials - OM1 - water reward with timeout, OM2 - no water reward and no timeout, and OM3 - no water reward and timeout. OM trials amounted, in total, to 15% of trials per session (Figure 4.a; Methods). In OM trials, the meta-cognitive component and the external feedback are pitted against each other. If the former plays a significant role, one might expect to see absent, or weaker, increases in accuracy in correct trials where we provided error feedback.

**Figure 4:**
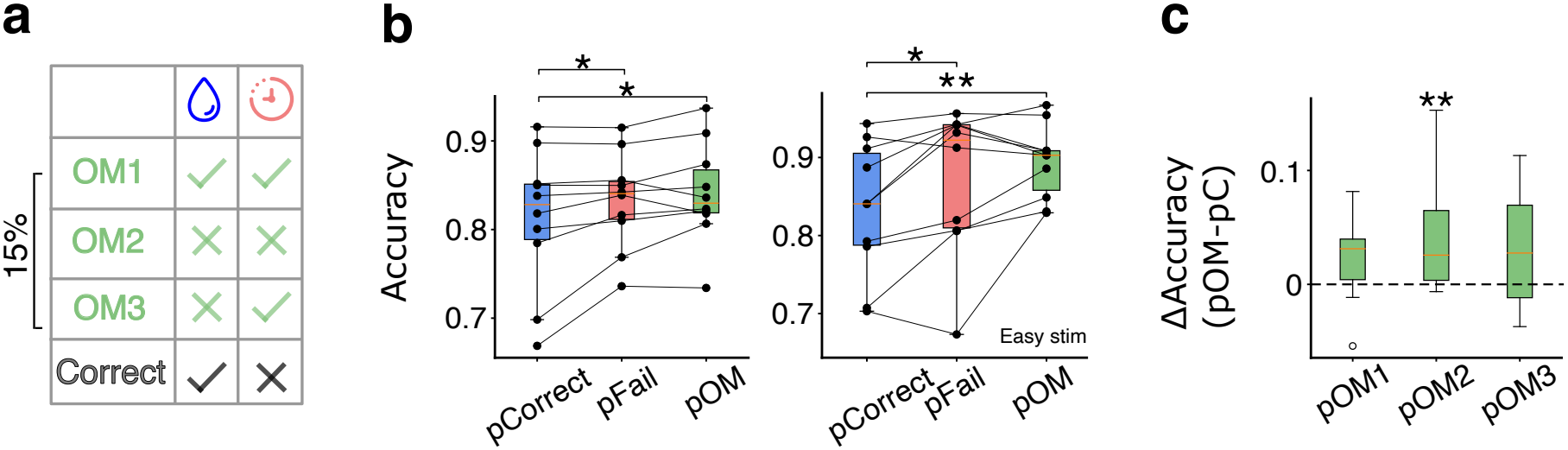
Manipulating feedback in correct trials induces accuracy improvement in the subsequent trial. **(a)** Table explaining the different ways outcome feedback was manipulated. OM trials amounted up to 15% of the trials in a session. **(b)** Left - Accuracy of 10 animals in this experiment conditioned on previous outcome (previous correct - blue, previous error - red) and whether the previous trial was an outcome manipulated trial, regardless of the type of OM trial (previous OM - green). Right - similar analysis but done only in easy stimulus trials. **(c)** Difference in accuracy between different types of post-OM and post-correct trials for each session.

First, we confirmed that, for this subset of animals, accuracy was also increased after errors compared to after corrects (Figure 4.b - Left, p <0.05, signrank test). After correct discriminations that received error feedback (OM trials) mice were also more accurate than after normal correct trials (Figure 4.b - Left, p <0.05, signrank test), in fact, they were slightly more accurate than after actual errors, although this difference was not significant (p *>* 0.05, signrank test). We reasoned that (error) feedback and the confidence of the mice in their own correct choices might most strongly oppose each other during easy discriminations. However, looking at the effect of outcome manipulations on correct easy trials showed the same effect as looking at all trials together regardless of difficulty (Figure 4 c): mice were more accurate during easy, correct, outcome manipulated trials than after easy correct trials (p <0.01, signrank test) , and accuracy after errors and correct outcome-manipulated trials was not significantly different (p *>* 0.05, signrank test). The different types of feedback manipulation - the absence of water (OM2), the longer waiting time until the next trial (OM1), or a combination of both (OM3) - all led to accuracy improvements, although this difference only reached significance for OM2 (p <0.01; signrank test; Figure 4 c), possibly because of the smaller number of trials on which each manipulation was performed. Overall, the results of this experiment suggest that the actual driver of behavioral adaptations related to outcome was the external feedback we provided after each trial – most notably the lack of water reward.

### The state-dependent effects of errors on choice behavior

Previous studies have shown that mice alternate between different discrete behavioral states during behavioral sessions in psychophysical tasks [49, 53–56]. We thus next examined whether the behavioral adaptations triggered by decision outcomes were state dependent. To do this, we used the GLM-HMM formalism [49]. We only used stimulus strength and repetition bias as predictors to define the hidden states because these are robust and have predictive power for all mice. After identifying the states in this way, we evaluated PEIA separately for trials in each state through the more complex GLMM we used in Figure 3 c.

The GLM-HMM was fitted with up to five latent states to determine the number of different strategies that best described the behavior. For model comparison, the test set log-likelihood of each GLM-HMM fitted to individual mouse data, was computed relative to a null coin-flip model (Figure 5.a - Left). The test set log-likelihood increased sharply initially and tended to saturate after 3-5 states. We found that 3 latent states offered a good compromise between accuracy and interpretability and used this number of states for the rest of our analyses. The three states comprised a well-performing (wP) state where the mice were more sensitive to the stimulus and had relatively low bias, and a low (lowF) and high (highF) frequency biased states in which mice were clearly biased towards one of the two spouts, and were less sensitive to the identity of the stimulus (Figure 5.a - right, and 5.b).

**Figure 5:**
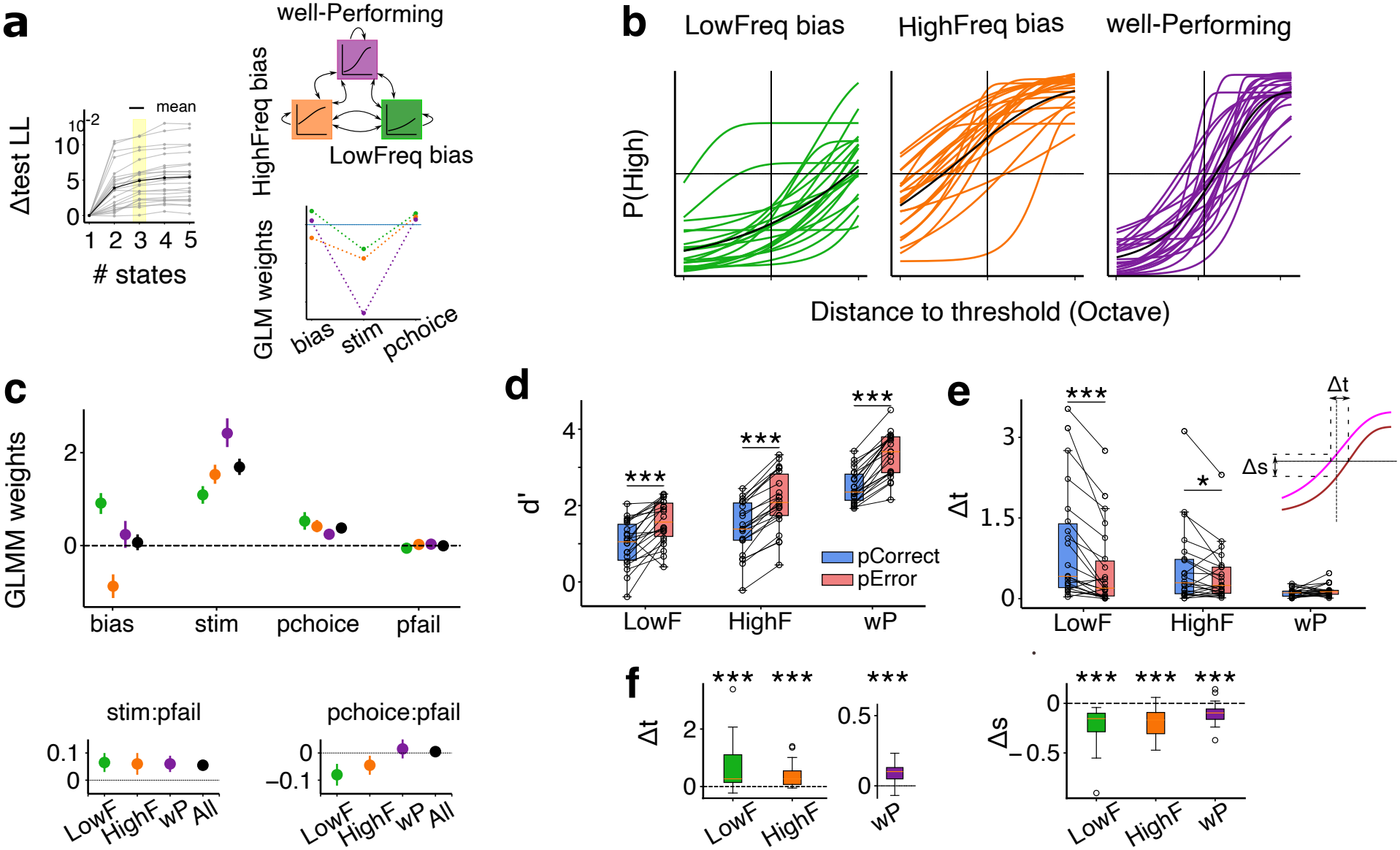
A 3-state GLM-HMM best describes the mice’s strategies and reveals how errors affect choice behavior. **(a)** Left - Model comparison among GLM-HMMS with different numbers of latent states relative to a null Bernoulli coin-flip model for each mouse (grey lines) and the aggregated data (black line). Top right - Schematics of the 3-state GLM-HMM that best explains the data, with different states named as the following: well-Performing (wF - purple), Low-Frequency bias (LowF - green), High-Frequency bias (HighF - orange). Bottom right - Inferred GLM weights for the 3 state model. **(b)** Psychometric curves fitted on state-segregated data per mouse. **(c)** GLMM predicting choice behavior fit on state-segregated data and all data (black). Top - Main predictors in the model. Bottom - Interaction terms of previous failure with other main predictors. **(d)** Discriminability *d*^*′*^ computed for each mouse (averaged across epochs for each state) conditioned on previous outcome (blue - after correct, red - afer error). **(e)** Similar to (d) but where, for each mouse, we compute the horizontal distance Δ*t* at performance level 0.5 of the psychometric functions conditioned on each of the two previous choices (see Inset for a schematic description of Δ*t*. Similarly, we denote the vertical distance at the frequency threshold between the choice-conditioned psychometrics as Δ*s*). This distance is then computed separately after correct and after error trials (same color code as in (d)). **(f)** Whisker plots showing the distribution of Δ*t* (left) and Δ*s* (right) across mice for each of the three states separately.

The wP state was the most prevalent within our dataset, followed by the highF and the lowF state (Supplementary Figure 4.a). Choice reaction times showed no significant difference among states, suggesting that the biased states do not necessarily imply disengagement (Supplementary Figure 4.a - Top, p *>* 0.05, signrank test). We then evaluated state occupancy and the frequencies of transitions between states both longitudinally across sessions, and within a session. Across sessions, state transition frequencies did not change, and the wP state became more prevalent in later sessions (Supplementary Figure 4.b). Within a session, transitions tended to decrease as the session progressed, but the relative prevalence of each state (wP higher than HighF higher than LowF) was similar throughout the session (Supplementary Figure 4.b)

We next investigated how errors in the previous trial influenced choice behavior in each state. For these analyses, in order to ensure a clearer distinction among the states, we only included trials with posterior state probabilities larger than 80%, and epochs whose durations lasted longer than 10 trials (which reduced the dataset by 30 % and resulted in median durations of 53, 45.5, and 101 trials for the LowF, HighF and wP states respectively; Supplementary Figure 4.c). The GLM weights corresponding to the main effects of bias, stimulus strength, previous choice and previous failure varied across states as expected: the offset was large and had opposite sign for two biased states, and was small in the well performing state. The stimulus weight was largest in the wP state and smaller in the biased states. All three states had positive weights for the previous choice predictor, showing that mice tended to repeat choices across states, although the magnitude of this weight was a bit smaller for the well performing state (Figure 5 c). Finally, the small magnitude of the weight for previous outcome (main effect) in all 3 states confirimed that errors *per se* did not induce High/Low biases in the next trial.

As before, the nature of the PEIA effect can be assessed by looking at the two interaction terms in the GLMM. The interaction of pFail with the stimulus was consistently positive for all three states (stim:pFail predictors (Mean & 94% HDI). LowF: 0.07 & [0.03, 0.1]; HighF: 0.12 & [0.07, 0.17]; wP: 0.08 & [0.04, 0.12]; All: 0.06 & [0.04, 0.07]), which suggests that errors systematically draw attention to the stimulus in the next trial regardless of the behavioral state of the mice (Figure 5 c, top right). The interaction between outcome and the tendency to repeat the previous choice was, however, state dependent. It was absent in the well performing state (in fact slightly positive) and negative in the two biased states (pChoice:pFail predictors (Mean & 94% HDI). LowF: -0.1 & [-0.14, -0.06]; HighF: -0.06 & [-0.1, -0.03]; wP: 0.006 & [-0.04, 0.03]; All: 0.004 & [-0.01, 0.02]; Figure 5 c, bottom right).

The results from the GLMMs were consistent with those obtained using univariate measures. The discriminability parameter *d*^*′*^ was clearly and significantly larger after errors in all three states (LowF, HighF, wP - p <0.001, signrank test; Figure 5 d). To assess the reduction in bias, we fitted psychometric curves on individual animal’s data conditioned on previous choice and calculated the distance between the frequency for which the psychometric function after a High or Low choice was equal to 0.5 (schematic illustration in Figure 5 e - Inset). We then checked how this distance – a quantitative estimate of the previous choice bias – varies depending on previous outcome. This analysis revealed that choice bias is significantly smaller after errors in both biased states (LowF - p <0.0001, HighF - p <0.05, signrank test), but not for the wP state (Figure 5 e). To confirm that lack of difference in repetition bias depending on previous outcome in the wP state was not due to a lack of bias to begin with, we computed the distribution of both the horizontal (Δ*t*) and vertical (Δ*s*; see Figure 5 e - Inset) shifts in the psychometric functions conditional on previous choice for each mouse. Although Δ*t* is smaller in the wP state, both Δ*t* and Δ*s* where highly significant in all three states (p <0.001, signrank test; Figure 5 f). Thus, errors reduce choice bias, but only in the biased states.

### The ACx is involved in frequency discrimination

The degree of involvement of ACx on simple pure frequency discrimination in mice and rats is not completely settled [57], with some studies reporting lack of involvement[58, 59] and others reporting small but systematic impairments from silencing of the ACx [7]. To test the role of the ACx in our task, we performed optogenetic inactivation in the ACx by activating ChR2-expressed interneurons [60] via LED-implanted cranial windows in behaving animals (Figure 6a; Methods). We first verified that we could reliably silence the ACx by recording population activity in the ACx using Neuropixel probes [61] from mice passively listening to pure tones (Figure 6.b). The spiking activity of most sound-responsive units was strongly suppressed during the period where the LED was ON (Figure 6.b - Left, Middle). Overall, activating GABAergic interneurons effectively silenced up to 90% of sound-responsive units in the 2 mice that were tested (Figure 6.b - Right), consistent with almost complete silencing of pyramidal neurons, and establishing the reliability of our silencing method.

**Figure 6:**
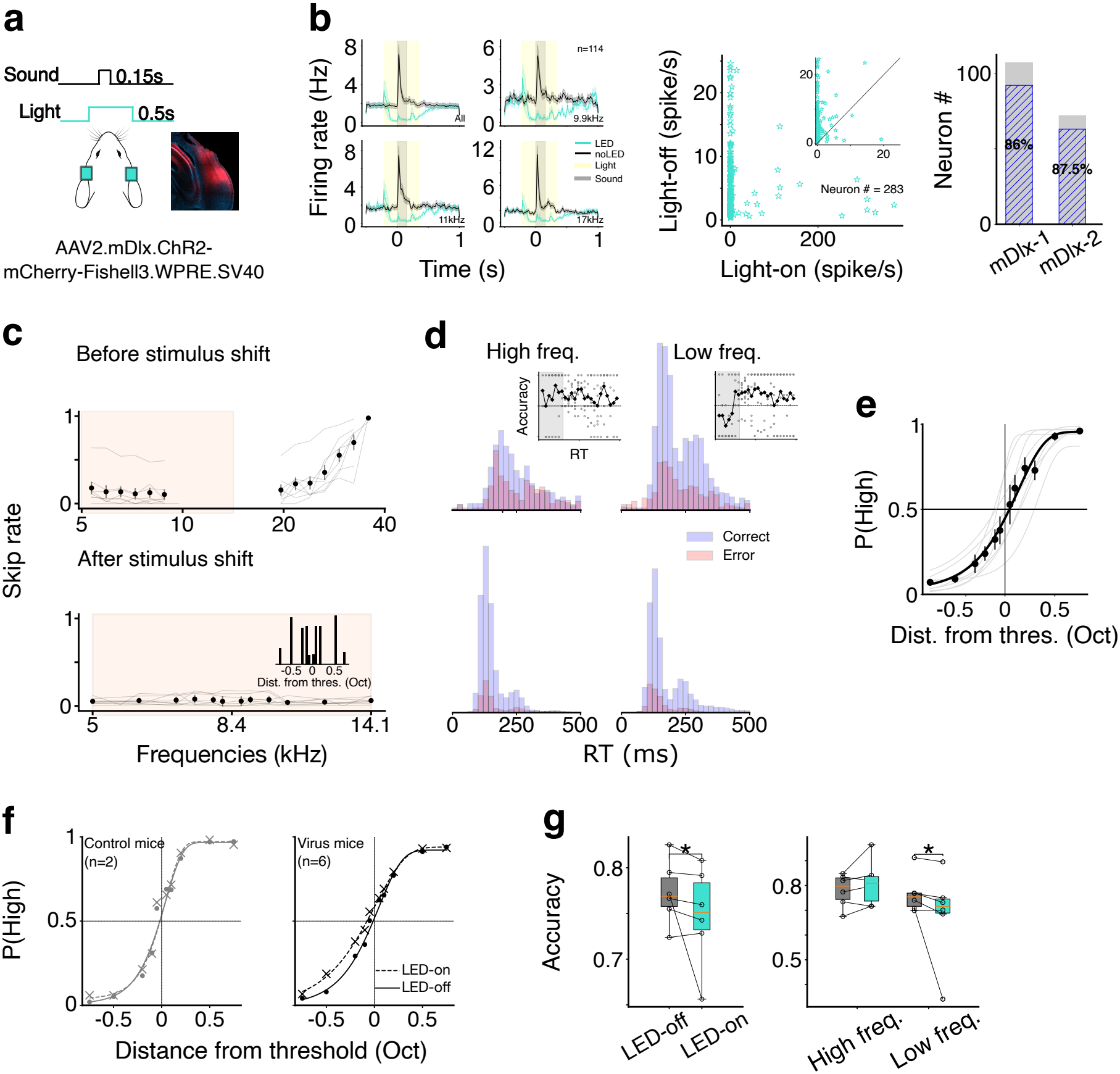
ACx inactivation induces choice bias. **(a)** Schematics of the ACx inactivation protocol. Left - Timing contingency of the recording experiment with LED trials. Right - histology of an example animal at the recording site. **(b)** Inhibition efficacy of the virus used in the study. Left - Firing rates of sound-responsive units in LED-on and LED-off intervals during sound on from 2 recordings. Middle - Average firing rate of sound-responsive, light-inactivated units (during sound on) from one recording, conditioned on all or selective frequencies. Right - Percentage of inhibited sound-responsive units in two recording sessions for the virus of interest. **(c)** LED-implanted animals exhibited a preference for sounds of lower frequency range. Proportion of skip trials (animals failed to respond to sound - skip rate) before (Top row) and after (Bottom) stimulus shift for the opto bach animals. Lines are individual animals and black dots are average data ± sem. Inset shows the example stimulus distribution for a session. **(d)** Reaction time distributions separated for High (Left)/Low (Right) frequency trials and conditioned on outcome (blue - correct, red - error) of LED-implanted animals before (Top row) and after stimulus shift (Bottom row). - similar to Top row but after stimulus shift, orange shade indicates the frequency range that matches the before and after the stimulus shift. Inset shows accuracy conditioned on RT for High (Left) or Low (Right) frequency trials, unfilled dots are individual animals and connected black dots are average of all animals, shaded region indicates sound-on duration. **(e)** Discrimination accuracy of LED-implanted animals after stimulus shift. Psychometric curves fitted on aggregated data (thick line) and individual animals’ (thin lines). **(f)** Psychometric curves fitted on choice data from control (left) and virus (right) animals, conditional on trial type (LED-off - thick lines, LED-on - dashed lines). **(g)** Left - Accuracy of virus animals in LED-off/on trials (grey - LED-off, turquoise - LED-on). Middle - Similar to Left but conditioned on High frequency trials and Low frequency trials.

The animals of this optogenetics experiment were initally trained with the same set of frequencies with the previous cohorts of 23 animals (category threshold of 13.7 kHz, see Methods). Although these mice readily learned the task contingency - lick in response to sound to get water rewards, and withhold licking to start the next trials - the fraction of trials where the mice did not lick within the response window (the ‘skip rate’) grew monotonically with sound frequency (Figure 6.c top), suggesting that they experienced difficulty perceiving high-frequency sounds. In response to this, mice adopted the strategy of preparing a response to the High spout ‘by default’, and then switching to the Low spout if they heard a Low frequency tone, effectively turning the discrimination task into a detection problem. This was evident in the proportion of High vs. Low licks in the very fast RT trials where the lick reflects anticipation, and in the asymmetry of the RT distribution for High and Low trials (Figure 6.d inset). Although a slight tendency towards biased anticipation to the high spout is evident in the larger dataset (see early bins of the RT distributions in Figure 1 d), this was more prevalent in this cohort (despite all mice starting training at 8-10 weeks of age).

In order to minimize this asymmetry, we changed the set of tone frequencies used in the experiment, pushing it towards the low frequencies. With the new set of tones, skip rates were low and uniform across the stimulus set (Figure 6.c bottom). We also enforced a longer window before sound onset where licking was penalyzed by a reset of the ITI, and this reduced anticipatory licks with very fast RT and thus made the RT distributions more symmetric (Figure 6.d bottom). Nevertheless, the original bias towards High did not completely disappear, and the psychometric function remained asymmetric, with essentially perfect performance for the highest frequencies (Figure 6.e). This idiosyncracy turned out to be very useful because it permits testing the role of the ACx in mediating a sensory-motor transformations with different degrees of automaticity. For our mice, responses to to High tones are more automatic, whereas responses to Low tones involve curbing this automaticity using the identity of the sound.

The 8 animals in this optogenetic experiment performed the task interspersed with 20% LED-on trials for at least 36 sessions. Light was on 100 ms before sound onset and lasted for 500 ms. Because optogenetic stimulation of the cortex can be perceived and could itself trigger responses [62], in a fraction of trials we turned on the LED at the appropriate time but did not present the sound (L+S- trials; Methods). Mice did not respond to the silencing of ACx in these trials (Supplementary Figure 5), confirming that optogenetic stimulation *per se* did not evoke licking in our task.

Comparing the shape of the psychometric functions in LED-on and LED-off trials revealed a moderate but clear difference as a result of the ACx inactivation: a slanting of the slope of the psychometric function for Low frequency tones (Figure 6.f). Although discrimination accuracy was overall impaired in inactivation trials (*p* <0.05; signrank test; Figure 6.g left), this effect was exclusively due to an impairment on Low frequency trials (*p* <0.05; signrank test; Figure 6.g right), whereas performance in High frequency trials was unaffected (*p >* 0.05; signrank test; Figure 6.g right). The asymmetry in the effect of silencing ACx in High and Low frequency trials could in principle be due to an asymmetry in the level of expression of the opsin across the tonotopic map in the ACx [63, 64] in such a way that neurons preferring High frequency tones were less effectively silenced. Although we could not test this directly in the behaving sessions, we examined whether our silencing protocol affected equally High- and Low-frequency preferring neurons in the electrophysiological experiments where we validated the efficacy of the silencing protocol. The injection strategy and coordinates in these experiments was identical to those used for the behaving mice. Both Low- and High-frequency preferring neurons were efficiently silenced in these experiments (Figure 6.b left), arguing against a frequency-dependent lack of silencing efficacy as the explanation of the silencing asymmetry observed behaviorally. Instead, we suggest that silencing of the ACx impairs performance when access to the identity of the sound is needed to guide the response (Discussion).

### ACx involvement does not increase after errors

Having established that there is an impairment in the task in trials where the ACx was silenced, we proceeded to test whether the effects of ACx inactivation are larger after errors (Figure 7a). This hypothesis was based on our previous observation that the state of the ACx (global firing rate and level of synchronization) just before stimulus presentation, had an effect of the accuracy of the upcoming sensory discrimination only after an error trial [8]. However, we found this hypothesis not to hold in our dataset. If anything, only the effect of ACx after correct trials reached significance (p <0.05, signed rank test), although the effect size was similar regardless of the outcome of the previous trial (Mean ΔAccuracy (between L+ & L-) for after correct: 0.029 & after error: -0.025; Figure 7b). A similar conclusion was reached when fitting two separate GLMMs for each outcome separately with the presence of inactivation as a regressor: there was a trend for performance to decrease regardless of outcome, but this trend only reached significance after correct trials (Mean = -0.18, 94% HDI [-0.31, -0.04]; for after error trials Mean = -0.11, 94% HDI [-0.29, 0.07]) (Figure 7c). Thus, the ACx does not appear to be more important for task performance after errors (see Discussion).

**Figure 7:**
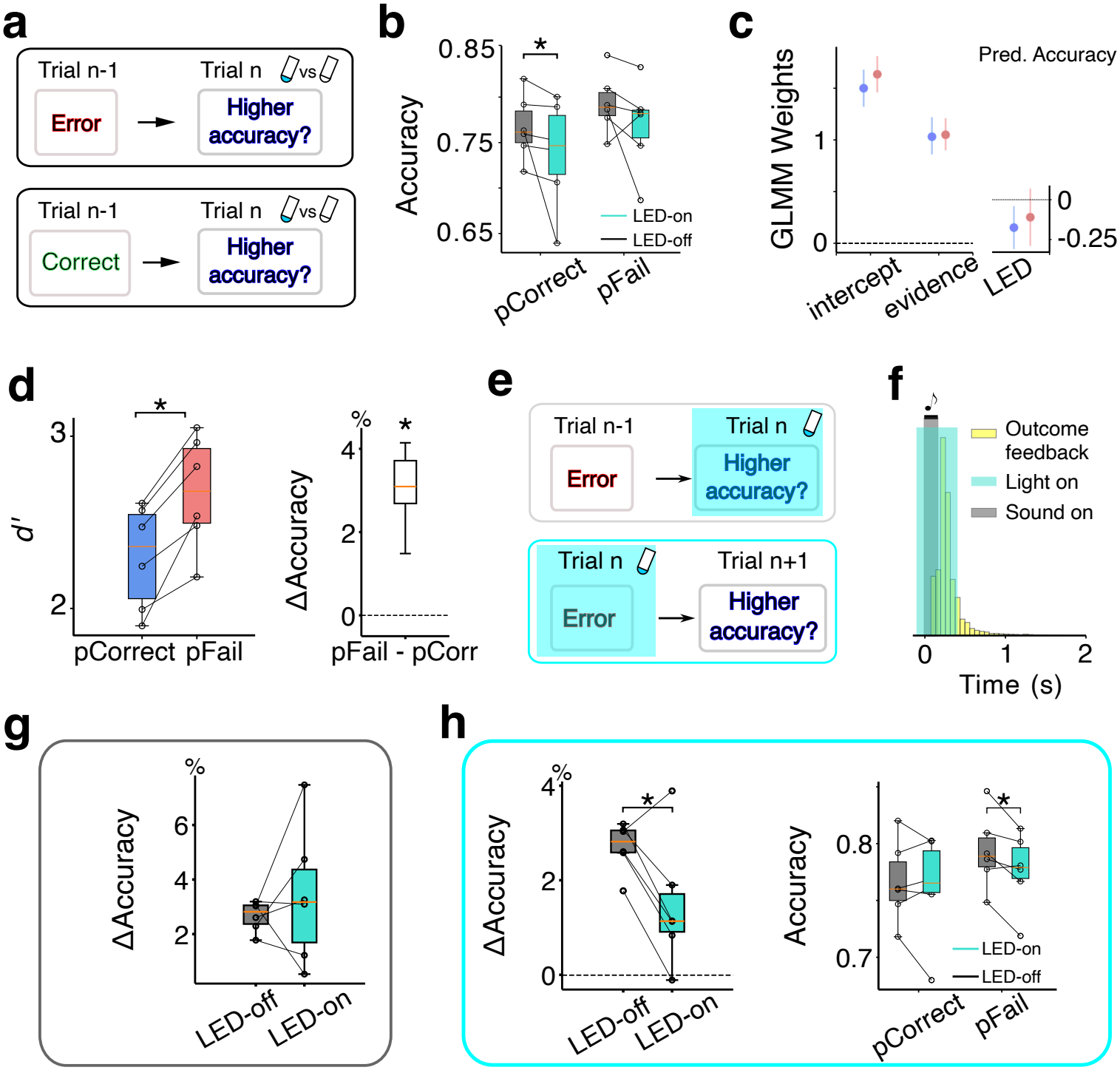
ACx inactivation alters the magnitude of error-driven increases in accuracy. **(a)** Schematic description of how ACx impairment might be outcome-dependent. **(b)** Difference in accuracy between light on (LED-on) and light off (LED-off) trials, conditioned on previous outcome. **(c)** GLMM predicting accuracy separately for after correct (pCorrect - blue) and after error (pFail - red) trials, with evidence strength and LED trial identity as predictors. **(d)** PEIA was present in the virus animals before optogenetic manipulation. Left - *d*^*′*^ conditioned on previous outcomes (previous correct - blue, previous error - red). Right - the difference in accuracy between previous error (pFail) and previous correct (pCorr) trials across virus animals. **(e)** Schematic description of the two ways in which ACx silencing could interact with PEIA. Light blue rectangle represents the trial where ACx was photoinactivated. **(f)** Histogram of the time of the second lick after sound onset in correct LED-on trials, which we use as a proxy for the time where outcome feedback is delivered. **(g)** Difference in accuracy between post-error and post-correct trials (ΔAccuracy) for the arrangement in (e) top. Each dot is one mouse. **(h)** Left. Same as (g) but for the arrangement in (e), bottom. Right. For the same arrangement, accuracy in post-correct and post-error trials for instances where ACx in the previous trial was, or not, inactivated.

### Involvement of the ACx in PEIA

Next, we investigated whether ACx silencing has any effects on the PEIA that we characterized in the previous sections. In order to do this, we first confirmed that mice in this cohort were more accurate after errors. Indeed, both the perceptual discriminability (*d*^*′*^) and ΔAccuracy measures confirmed that this was the case (Figure 7d).

There are two possible ways in which ACx inactivation could interact with the PEIA. First, it could be that silencing the ACx in one trial would alter the improved accuracy in this same trial that mice would display if they made an error in the previous trial (Figure 7 e, top - gray box). Second, it could be that silencing ACx in one trial alters improvements in accuracy in the *next* trial (Figure 7 e, bottom - cyan box). The moment where the mice receive feedback (the time of their second lick after sound delivery) largely overlaps with the period where ACx is silenced (Figure 7 f) which suggests that there might in principle be an interaction between inactivation and error registration.

We found that there was no difference in the amount of accuracy improvement due to an error in the previous trial when the ACx in the current trial was photoinhibited or not (Figure 7 g; p *>* 0.05, signrank test). In contrast, and to our surprise, when mice made an error in a trial where the ACx was photoinhibited, the improvement in accuracy in the next trial was lower than in trials were errors were made with an intact ACx (Figure 7 h, left; p <0.05, signrank test). Thus, even though silencing the ACx lead to more errors (Figure 6 f,g), giving us increased power to examine the presence of PEIA, PEIA in these trials was in fact reduced. The inactivation itself did not lead to performance increases, as accuracy in post-correct trials did not differ depending on whether, in those correct trials, ACx was silenced or not (Figure 7 h, right). Instead, the data suggests that ACx photoinactivation in an error trial partially interferes with the error-driven accuracy increases in the next trial (Figure 7 h, right; p <0.05, signrank test).

## Discussion

In this study we analyzed behavioral adjustments of mice triggered by errors made during discrimination of the frequency of a pure tone, focussing on adjustments of discrimination accuracy (post-error increases in accuracy; PEIA). Using a large dataset, we showed that mice robustly discriminate better after errors, but that slow fluctuations in performance can obscure this effect (Figure 2). We found that PEIA can be induced in correct trials by providing error feedback, suggesting that, as far as accuracy adjustments are concerned, internal signals related to decision-confidence do not override external signals about performance (Figure 4). We also showed that errors lead to performance improvements mainly by drawing attention to the stimulus in the next trial, but also by reducing the repeating bias of the mice while they are in ‘biased’ states where they tend to respond to one of the options more often regardless of the stimulus (Figure 3-5). Inactivation experiments showed that the ACx is most important in the trials in which choices depend more strongly on identification of the identity of the sound, as opposed to being the result of prior knowledge (Figure 6). Finally we showed that impairments in discrimination accuracy due to the transtient inactivation of the ACx are not larger after errors, like we had previously hypothesized [8]. We also did not find evidence that an intact ACx was necessary for the implementation of the improvement in accuracy triggered by a previous error. However, an intact ACx does appear to be important for the registering of the error, in such a way that mice displayed a smaller improvement in performance after an error made when their ACx was inactivated (Figure 7).

We are not the first to call attention to potential problems in making assessments of behavioral adjustments after errors. Most attention has been paid to the quantification of PES [65, 66], and it has already been noted that slow fluctuations within a session of variables correlated with both accuracy and RT, such as motivation/fatigue, might bias estimates of PES [65]. We observed a related difficulty for the quantification of PEIA if accuracy itself varies slowly, which will tend to concentrate errors on epochs of lower perfomance, biasing PEIA downward, or even reversing its sign (Figure 2 g,h). In preliminary analyses we focused on slow fluctuations in performance within sessions measured using a certain window of trials, but we observed that the bias grew with the size of the window, and that the dominant bias came actually from across-session fluctuations in performance. We conclude that it is important to compute the relative accuracy in post-correct versus post-error trials within sessions first, and then average these estimates across sessions. Some studies aggregating data across sessions first before computing the relative influence of previous outcome on accuracy reported worse performance after errors [33, 34]. It would be interesting to check if these results remain robust when within-session differences in accuracy are computed first.

That said, other factors can also contribute to whether PEIA is observed or not. Some evidence suggests that in the epoch immediately after an error there is a reduction in the efficiency of sensory processing [44, 45] (but see [46]), which would promote more mistakes after errors, and that the reallocation of attention which promotes PEIA takes longer [67]. The results of our experiments were consistent with these findings: shortest ITIs are associated to lower accuracy in the next trial, including when conditioning on the effect of reward by considering only post-correct trials. After errors, ITIs no longer had an effect, presumably because, due to the penalty time, ITIs after errors were quite long (9.65-13.74s as 25-75^th^ percentiles). When using previous failure and the length of the interval since the previous trial as regressors in a model predicting accuracy, we found that both errors and long ITIs were associated to more accurate decisions. Interestingly, the weight of the coefficient capturing their interaction was negative, suggesting that their joint effect saturates (Supplementary Figure 2).

Consistent with previous studies [55, 68], we found that the behavior of the mice alternated between periods of higher performance whether their choices reflected primarily the sensory stimulus, with periods where they were biased towards the High or Low actions (Figure 5 and Supplementary Figure 3). Because the reliance on the stimulus during this biased states is lower, one could hypothesize that these are simply disengaged states. However, we found that the behavior of the mice displayed overall stronger behavioral adaptations after errors during the biased states. Whereas errors led to an increased reliance on the sensory stimulus across all states, during the biased states they additionally led to a reduction in repeating bias. While it is possible that to some extent the state-dependence of this last effect is due to a ceiling effect (as the repeating bias was larger during the biased states – but note that it was still present and highly statistically significant also in the well performing state; Figure 5f) behavioral adjustments were clearly not smaller in the biased states. This suggests that these states might not correspond to periods of disengagement from the task. Rather, we find it more plausible that these epochs correspond to periods where the mice are actively ‘testing’ alternative hypothesis about the state of the task/environment, i.e., that rewards are lateralized, while still sensitive to feedback [69]. On the other hand, the state-independent increase in the weight of the stimulus after errors can be construed as an increase in attention towards the sound after errors. Consistent with this view, attention towards behaviorally relevant visual stimuli has been reported to increase after errors [46, 70].

Multiple studies have investigated the contribution of the ACx to pure tone discrimination, typically finding small (although sometimes significant) contributions [7, 57–59]. We found a moderate but clear impairment in responses to the lower frequency stimuli but no effect for higher frequency sounds (Figure 6). The electrophysiological experiments we performed to validate the silencing method revealed efficient silencing of neurons responding to high-frequency tones (Figure 6b), arguing against an interpretation of the behavioral result in terms of an asymmetry in our ability to silence neurons with high- versus low-frequency preferences. Instead, we believe the results should be understood in the context of the strategy developed by the mice to solve the task, which treated the High response as a ‘default’ which was overriden when a low frequency stimulus was detected. We interpret the results as providing evidence that the ACx becomes important when the identity of the sound needs to be used to guide responding. This interpretation is consistent with the results of a recent study which investigated the role of the ACx in discrimination of the frequency of sinusoidally modulated noise [71]. They found that silencing of the ACx modulated the relative weight of the stimulus versus prior-choice on the responses of the mice, concluding that mice fell back on internal priors when the ACx was impaired. In our case, the mice adopted a strategy where these priors are frequency dependent, which explains why the behavioral impairment caused by ACx inactivation depended on the frequency of the stimulus.

Based on our previous findings [8], we had hypothesized that the impact of ACx inactivation would be larger after error trials. This followed from the observation that the firing rate and synchrony in the baseline period before the stimulus was presented, were only predictive of discrimination accuracy after errors. Instead, we found that the performance drop due to ACx inactivation was similar after corrects and after errors and only reached significance after correct trials (Figure 7b-c). This finding suggests that the inprovement in discrimination accuracy after errors is not a consequence of specific error-driven changees in activity in the ACx per se. Because our observation was based on patterns of spontaneous activity during the pre-stimulus baseline, it is possible that those patterns are more global [72]. It could be that the relevant error-driven changes are taking place somewhere else, but that baseline spontaneous activity patterns in that area and in ACx are correlated. This is consistent with our finding that silencing of the ACx again did not have an impact on the magnitude of the accuracy improvement triggered by an error in the trial prior to the inactivation (Figure 7g). Together both of these findings point to an alternative site as critical for the expression of PEIA when the mice made an error in the previous trial.

Surprisingly, however, we found that an intact ACx was necessary for the observed increase in accuracy cause by an error *in the next trial* (Figure 7h). Although the way in which the ACx mediates this change in performance is still unclear, it appears that the ACx participates in the registration of the error that will subsequently modulate RT and accuracy. A large body of work has shown that medial frontal regions (mPFC), specially the anterior cingulate cortex (ACC) are important for error monitoring [26, 33, 73–75]. The mPFC/ACC could work in tandem with peripheral cortical areas contatining representations important for the task at hand. Indeed, Norman *et al*. [33] recently identified a pathway from the ACC to visual cortex (ACC_VIS_) whose involvement in performance is outcome-dependent. Activity of these neurons increases after errors and their optogenetic activation (inactivation) increased (decreased) performance exclusively after errors, including perturbations of the axon terminals in visual cortex. Time-resolved perturbations showed that manipulations of the ACC_VIS_ pathway only have an effect close to beginning the trial following an error (late ITI), whereas early in the ITI they are ineffective. Our manipulation silences excitory neurons in ACx (i.e., the putative recepients of feedback from ACC [76, 77]) and, in contrast with [33], leads to a performance decrease when it includes the previous trial and response period. However, there are several differences between the two experiments: First, the task is very different, a 5-choice serial RT task (5CSRTT) in [33] versus a 2AFC frequency discrimination task for us. In the 5CSRTT, the outcome of the previous trial mainly affects the probability of an omission (trials where the mouse does not produce a response when the visual stimulus appears), and similarly only omissions are affected when ACC_VIS_ neurons are manipulated. In contrast, errors in our task only affect the accuracy of the next valid trial, and do not affect the probability that the mouse will not respond to the stimulus (Supplementary Figure 1 1). Second, the effect of errors on the behavior of the mice seems reversed in the two experiments. In the 5CSRTT of Norman *et al*. [33], mice after errors perform *worse* (although, as far as we can tell, the possible confounding effect of slow variations in performance – including session to session variations – was not assessed in [33]) mainly through an increase in omissions. Our mice, on the other hand, perform *better* after errors mainly through an increase in attention in the next trial. Thus, in the 5CSRTT, errors appear to signal transitions into periods of disengagement (which can be reverted by ACC_VIS_ activity) and do not trigger compensatory adjustments *per se* (because an error is likely to be followed by another error), whereas in our task animals are performing difficult sensory discriminations and are expected to make errors even when fully engaged, and these errors do trigger compensatory adjustments by default.

Other studies have documented neural correlates of trial outcome directly in peripheral brain regions, both sensory and motor. For instance, vasoactive intestinal polypeptide (VIP)-expressing interneurons in the ACx [78] and other cortical regions [79] respond to negative reinforcement, and neurons in primate ACx have also been shown to represent reward magnitude [80]. Neurons in the superficial layers of primary motor cortex also signal errors independently of the movements that led to those errors, and silencing of these neurons during the inter-trial interval interfered with learning [81]. Our manipulation of ACx could disrupt the neural representation of outcomes, which might be necessary for proper error registration, even if the expression of the error-driven adjustments in performance do not appear to require the ACx in our task. This hypothesis could be tested either by examining whether neural representations of errors in the ACC are affected by ACx silencing, or by testing if inhibition of the direct pathway from ACx to ACC [82] during reward feedback disrupts PEIA in the next trial.

## Methods

### Headbar surgery

During induction of anaesthesia, animals (C57BL/6J mice, 6-8 weeks of age, 20-22g body weight) were anesthetized with 2-3% (volume in O2) isoflurane (Vetflurane, Virbac) and subsequently mounted in a stereotactic apparatus (RWD Life Science) on a heating pad (Beurer). Once animals were stably mounted, isoflurane levels were lowered to 1-1.5% and the eyes were covered with ointment (Bepanthen, Bayer Vital). The head was shaved and the scalp cleaned with betadine. A midline incision was performed to expose lambda and bregma, which were subsequently used to align the skull with the horizontal plane of the stereotactic frame by measuring their position with a thin glass capillary (Drummond Scientific). The skull anterior of bregma was exposed by cutting a small area of skin. The exposed area was cleaned with betadine and slightly roughened by scraping it with a surgical blade (Swann-Morton). This procedure improved the attachment of the glue forming the base of the implanted head bar. Subsequently, the skull was dried with sterile cotton swabs and covered with a thin layer of super glue (UHU). To further increase long-term stability, four 0.9mm stainless steel base screws (Antrin Miniature Specialties) were placed in the skull. The exposed skull and base screws were then covered with dental cement (Tap2000, Kerr). A custom designed head bar (22×4×1mm, aluminium, GravoPlot) was lowered into the dental cement while still viscous until the head bar was in contact with the base screws. Subsequently, an extra drop of dental cement was applied to the centre of the head bar in order to fully engulf its medial part. The remaining skin incision along the midline was then sutured. The animals were injected with buprenorphine (opioid analgesic, 0.05 mg/kg) into the intraperitoneal cavity.

### Training procedure

The headbar implanted animals were water deprived for 24h before the first handling session. The aims of handling were to accustom the animals to the experimenter, the aluminum tube that housed the animals during task performance, as well as the practice of retrieving water from spouts in front of the tube as a part of the reward delivery system. Thus, in each handling session, an aluminum tube was put in the animals’ home cages with a spout - water valve attached to one end. Animals were let to roam freely in the cage and enter the tube voluntarily, when they would be presented with water from the spout. A handling session lasted for 30min per mouse or until they drank up a maximum of 1.5mL of water, which usually took 2-3 sessions for the latter criterion to be fulfilled. The animals were also placed in the experimenter’s gloved hands for a few minutes every session so they could get used to being handled. Once mice were handled and regularly came inside the tube for water retrieval without exhibiting signs of anxiety or caution, training for task performance followed. Mice were placed in the behavioral setup and head fixed with two water delivery spouts approximately 1cm away. At the start of each training session, free water was delivered upon licking at either spout. Lick detection was based on junction potential measures between the aluminum tube and the stainless steel lick spout [94]. Once 15 rewards each side were consumed, animals entered the first trial of the session. At the start of a trial, a pure tone of either 10 or 28kHz at 60dB loudness was presented for 600ms from two loudspeakers stationed 2cm away from the animals’ ears. The sounds were selected in a pseudo random order, with no more than 3 repetitions per condition. The identity of the sounds was mapped to the location of response spouts, and the animals needed to learn that mapping by licking to the corresponding spout in a 2s response window after 150ms of sound onset. Importantly, the mapping of frequency and response spouts was counter balanced in all cohorts trained lest systematic sound-response preference was developed. The first lick in the response period, if correct, triggered a 3µl water reward, while no punishment was set for incorrect responses. The next trial started after a fixed intertrial interval of 500ms. To keep animals engaged, in 10% of trials a free water amount of 3µl was delivered at the onset of the response period. Those constituted phase 1 of training, of which animals learned to associate sounds with an opportunity to work for water retrieval. Animals are proceeded to phase 2 if they responded to 90% of consecutive unprimed trials (20-trial window) regardless of the accuracy. In phase 2, sound presentation was reduced to 150ms, response period was reduced to 1s, and ITI was increased to a variable duration of 4-7s. From this training stage onwards, animals were required to withhold licking for 1s to initiate a new trial. Mice proceeded to phase 3 if they responded to 90% of consecutive unprimed trials correctly. In phase 3, while the same timing structure was retained, a punishment of 6s was added after incorrect trials. Animals stayed in this phase until 3 consecutive sessions reached a d-prime higher than 1 on average. If at any time animals exhibited an exclusive preference of one spout over another, they were encouraged to to lick to the unpreferred spout by additional water rewards in that spout, while the corresponding sound was also presented repeatedly until the bias behavior dissipated. Once animals demonstrated reliable task contingency acquisition, additional frequencies closer to threshold (13.7kHz) were gradually introduced until the learned easiest frequencies were 0.6 octave away from threshold. Animals usually took 4-6 weeks to reach steady state level with relative difficulty of stimulus distribution, with infrequent needs for bias correction. All trials with free rewards or were manipulated were excluded from analysis.

### The dataset

A total of 30 animals were trained in the training procedure detailed above throughout the years. Animals that did not acquire the task contingency or failed to maintain steady state performance were excluded from analysis, which amounted to 7 animals in total. The dataset then comprises of 23 animals at steady state encompassing 993 sessions, on average 43 sessions per animal, with about 187±65 trials per session.

### Outcome manipulation experiment

To assess whether the animals needed external feedback for error registration, we designed another phase called Outcome manipulation (OM) (phase 5) of training, in which correct trials’ feedback were omitted in several ways. In the first type of OM, termed OM1, water was still delivered but also a period of time penalty similar to an incorrect trial. In the second OM type (OM2), water reward was omitted but no time penalty was in place. In the third OM type (OM3), water reward was omitted and a pentaly period was put in place. These OM trials amounted to 15% of trials per session. For this experiment, 10 animals from the large dataset was subjected to this phase.

### Virus injection

Six mice were injected bilaterally in auditory cortex (2.8mm posterior, 2.2mm medio-lateral to bregma under a 35°medio-lateral angle) with an adeno-associated virus (AAV) to induce expression of Channelrhodopsin -2 (ChR2) in GABAergic interneurons using the mDlx promotor (*AAV* 2.*mDlx*.*ChR*2 *− mCherry − Fishell*3.*WPRE*.*SV* 40, Addgene83898, UPenn Vector Core). Within each site, injections were made at 2.5mm below the cortical surface per hemisphere, with 20 µl injected per pulse, and a total of 100µl in volume each injection. Control animals were injected with PBS with the same volume and injection protocol.

### Electrophysiological recordings for the quantification of inhibition efficacy

Recordings were made using Neuropixels (Phase3A Option 3) electrode arrays, which have 384 selectable recording sites out of 960 sites on a 1cm shank. Probes were mounted to a custom 3D-printed polylactic acid piece and affixed to a steel rod held by a micromanipulator (uMP-4, Sensapex Inc.) Six to twelve hr prior to the first probe insertion in the left hemisphere, mice were deeply anesthetized with 2–3% (volume in O2) isoflurane, mounted in a stereotactic apparatus and kept on a thermal blanket. The eyes were covered with ointment. Isoflurane levels were subsequently lowered to 1–1.5%. The animal’s head was placed in a stereotactic frame using the head bar. The skin covering the areas above the recording sites and the midline was removed and the exposed skull was cleaned from periostium with a surgical scalpel blade and cleaned with betadine and dried with sterile cotton swabs. Subsequently a small craniotomy was performed above the desired recording site (2.8 mm posterior, 2.2 mm medio-lateral to bregma under a 35° medio-lateral angle). The exposed dura mater was opened using a small needle (BD Microlance 0.3 × 13 mm). and subsequently the recording silicone probe was slowly lowered to the desired depth (2.5 - 2.8 mm from brain surface). Probes were inserted with the shanks in a medio-lateral orientation, so that the four shanks in the final position approximately span the cortical layers. Electrodes were allowed to settle for 10-20mins before recordings started. All recordings were done in the left hemisphere. The spike acquisition system composed of a Neuropixels probe connected via a headstage to an IMEC PXIe data acquisition module within PCI eXtensions for Instrumentation (PXI) hardware (PXIe-1071 chassis and PXI-6132 I/O module, National Instruments) that sampled neural signals at 30 kHz. Candidate action potentials were then extracted and sorted using Kilosort 3, and manual curation was performed to identify single and multi-activity units.

### Optogenetics experiment

Animals with virus/PBS injections and LED-implanted cranial windows were rested for 2 weeks before training started. They were trained similarly to the big dataset cohort, but with a change of the frequency threshold to 8.4kHz. After achieving stable performance, they were proceeded to the opto phase. For the optogenetics experiment in behaving animals, to control for possible light-evoked, task-unrelated behavior, we added 8% of control trials, half of which had light on but no sound (L+S-), and the other half lacking both light and sound stimuli (L-S-) (Supplementary Figure 5). As our analyses showed that animals did not respond to light, these control trials were taken out after 5 sessions of the opto phase. In light trials, light was delivered 100ms before sound stimuli and lasted for 500ms. These trials accounted for 25% of a session.

### Bayesian estimation of Generalized linear mixed models (GLMM)

To analyze animals’ performance and choice behavior, we performed Bayesian estimation of Generalized linear mixed models using custom Python scripts. Specifically, we modelled the observed data (either accuracy or responding High/Low) with a binomial distribution using a logit link function. To account for heterogeneity across grouping factors, while harnessing the robustness of parameter estimation, we fitted the models with group-level, mouse-specific, and session-specific parameters. At the group-level, weak priors were specified for the mean (Gaussian with mean 0 and standard deviation 10), and variance (Exponential, mean 5) for all parameters. At the mouse-level, parameters for each mouse were calculated using Gaussian with means and variances drawn from the estimated group-level parameters. At the session-level, the intercepts for each session were calculated using Gaussian with means and variances drawn from the corresponding mouse-level intercepts. The model specifications are as follows:

Base model for predicting accuracy:

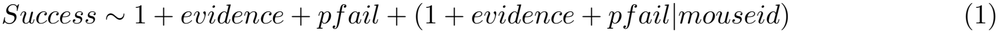

Nested model for predicting accuracy:

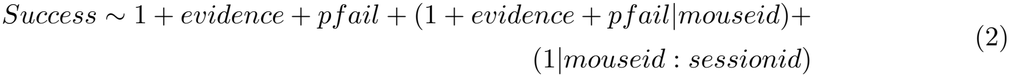

Choice model with interaction with previous outcome:

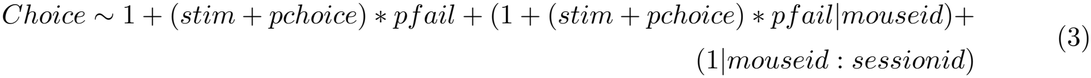

Posterior estimation was performed with Markov Chain Monte Carlo sampling based on the No-U-Turn algorithm (Salvatier et al., 2016). The sampler was tuned using 1000 samples, and 20000 samples were then drawn. Parameter estimation was assessed after discarding the first 5000 samples which likely were not representative of the posterior due to nonstationarity. Chain convergence was examined by visual inspection and R-hat diagnostic values. Expected log pointwise predictive density (ELPD), which quantifies how well a model is expected to predict new observations, was used for model comparison. ELPD was estimated by leave-one-out cross-validation (LOO-CV) (hence ELPD-LOO) using the Arviz package. To determine the significance of the difference between models (termed ELPD-diff) from a statistical perspective, the standard error of the difference in ELPD between models being compared was multiplied by 1.96 (the z value corresponding to the two-tailed p <0.05 standard) to retrieve a cutoff of significance for the ELPD-diff. Thus, a statistically significant difference in predictive performance means ELPD-diff is larger than the cutoff value [83].

### GLM-HMM analysis

We used a hidden Markov model with Bernoulli generalized linear model observations (GLM-HMM) to explain choice behavior of choosing low frequency in a given trial. The fitting procedure is done as similar to [49] using a modified version of the SSM python package. In brief, the Bernoulli GLM is parameterized as,

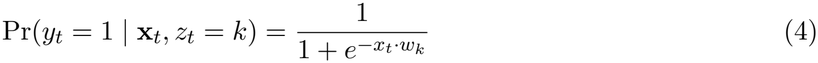

is the probability of predicting a low frequency response in a trial t, given the intput vector **x** (bias, stimulus and choice history) with the GLM weights w and the latent state z. A model with K hidden states has a KxK transition matrix specifying the probability of transition from any state to any other at each trial t; a K-dimensional vector representing the initial state probabilities, and the observation parameters aforementioned. The full set of parameters was learned directly from each animal’s choice data via the expectation-maximization (EM) algorithm.

We fitted models with up to 5 states for each animals’ data, with the initialized weights learned from the fits of cocatenated data from across animals. To assess model performance, we performed five-fold cross validation and the log-likelihood of the held-out one-fifth of trials in a session is calculated using the fit parameters. To assess the predictive accuracy of each model, we also performed five-fold cross validation and obtained the posterior state probabilities for the held-out trials. The weights of the inferred state were then used to predict the choice, which is compared to the empirical data for model prediction accuracy. The number of states was chosen as the maximum of the plateau of the test LL as well as the predictive accuracy. We then used the state information to segregate data into their corresponding states and performed further analyses, as shown in Figure 5 and Supplementary Figure 4

### Statistics

In figures containing coefficient estimates from GLMM models, the 94% Highest density interval (HDI) of each posterior distribution - the credible interval that has a 94% chance of containing the true values of the coefficient estimates - was also displayed. In Bayesian statistical modeling, the decision to which value to use for representing the HDI of the posterior distribution is considered arbitrary, as long as it is large enough to illustrate the shape of the distribution [84]. Since 94 is the default value of Arviz, a python package for analysis of Bayesian models, we settled on this value for the examination of our posterior distributions. Unless otherwise stated, Wilcoxon signed rank test was used for testing for significance. To fit psychometrics curves, the Psignifit Python toolbox was used [85, 86]. To test for differences in the slopes between post-error and post-correct trials, we retrieved the slopes from each psychometric fit on data conditional on previous outcome and took their difference as a test statistic. We then computed the distribution of the test statistic under a null hypothesis by randomly shuffling the previous outcome label within each mouse, and we then computed the fraction of the surrogates from this distribution for which the value of the test statistic was equal or larger than in the actual observed data.

## Code Availability

Custom Python scripts used for data analysis and to produce the figures are available upon request.

## Acknowledgements

We thank Davide Reato and Juan Castiñeiras for comments on the manuscript. Raphael Steinfeld was supported by doctoral fellowship SFRH/BD/52219/2013 from the Fundação para a Ciência e a Tecnologia (FCT). AR was supported by the Champalimaud Foundation, a Marie Curie Career Integration Grant PCIG11-GA-2012-322339, the HFSP Young Investigator Award RGY0089, the EU FP7 grant ICT-2011-9-600925 (NeuroSeeker), grants LISBOA-01-0145-FEDER-032077 and PTDC/MED-NEU/4584/2021 from the FCT, and Caixa Health grant HR23-00799 from La Caixa Foundation.

## Author contributions

A.N., R.S and A.R. conceived the project, A.N., R.S and A.R. designed the experiments, A.N, performed the experiments with initial assistance from R.S., M.F, performed initial behavioral experiments, A.N and A.R. designed the analysis, A.N. performed the analysis and curated the data. A.N and A.R. wrote the manuscript with feedback from all authors.

## Supplementary Note

In this note we describe a simple model that explains how heterogeneity in accuracy across sessions can obscure the identification of post-error increases in accuracy if they are computed without conditioning on session. We consider a 2-state Markov chain which specifies the probabilities of the outcome of a trial given the outcome of the previous trial (Figure 2 g, Left). We denote by *p*_*XY*_ the probability that the outcome of the current trial is *X* given that the outcome of the previous trial was *Y* . Because there are only 2 possible outcomes in each trial, it is the case that

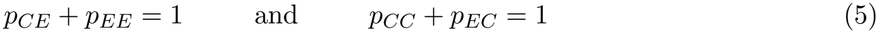

We can arrange these probabilities in a transition matrix *T* for the Markov process

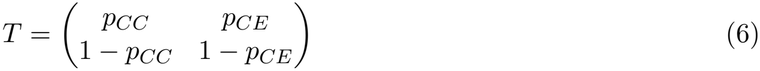

Given these transition probabilities, the overall probabilities of correct *p*_*C*_ or error *p*_*E*_ in a session correspond to the steady states of the transition matrix, i.e.,

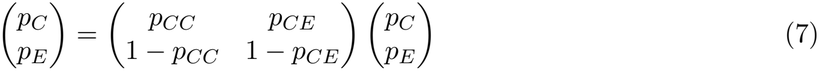

This means the vector of occupancies of the *C* and *E* states in a session is an eigenvector of the transition matrix with eigenvalue 1. Solving the eigenvalue equation we obtain

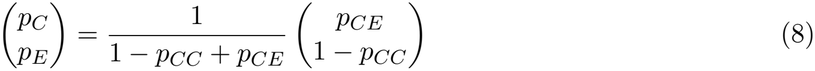

where we have chosen the normalization of this eigenvector so that the occupancy of the two states sums up to 1. We consider a situation where there are two sessions, 1 and 2 (the simplest case, which generalizes trivially to any number of sessions). For each of the two sessions, the model produces post-error increases in accuracy by setting the probability of being correct after an error to be greater than the probability of being correct after a correct trial, i.e.,

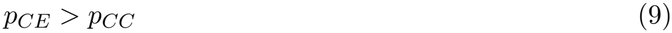

but these probabilities change across the two sessions. We then want to compare the difference between the average across sessions of the difference between the probability of being correct after an error and that of being correct after a correct computed in each session separately, i.e.,

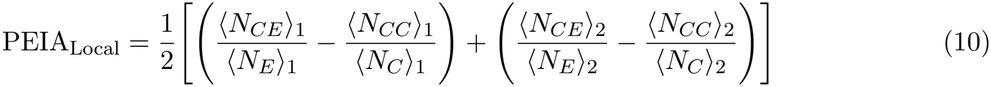

to the same quantity, but where the probabilities are calculated pooling trials across sessions

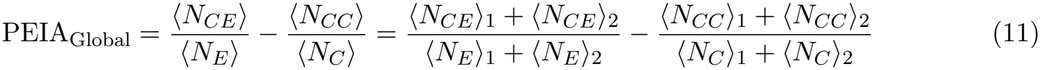

Note that, if a session has *N* trials, then for session *i* = 1, 2 and previous outcome *X* = *C, E*, it holds that

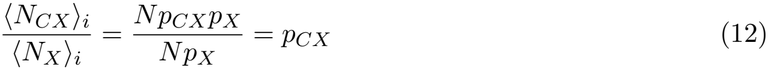

Thus, it follows that

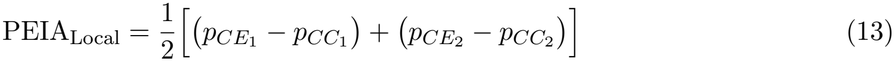

And

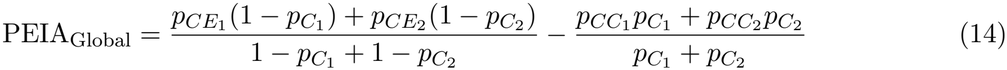

To proceed more systematically, we parametrize the problem in the following way. For each session, we’ll assume *p*_*CC*_ *>* 0.5 and we’ll define

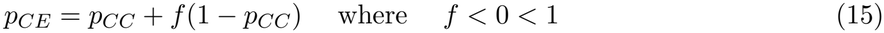

When *f* = 0 there is no local increase in accuracy after errors. When *f* = 1 the probability of a correct trial after an error is maximal and equal to 1. Without loss of generality, we’ll assume that the fractional increase in accuracy after errors *f* is the same for the two sessions. Regarding the difference in accuracy across the two sessions, we will assume that there is a baseline probability *P*_*C*_ *>* 0.5 of being correct across sessions, and that each session deviates upward or downward from this probability by the same fractional amount. Thus

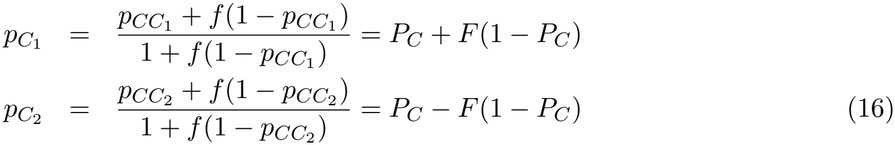

where again 0 <*F* <1. When *F* = 0 the two sessions have the same parameters and when *F* = 1 the two sessions are maximally different and the overall probability of correct in one of them is equal to 1. We can use these equations to express *p*_*CC*_ in terms of the other parameters

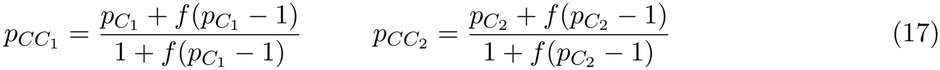

and using the expressions for 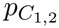 in terms of *P*_*C*_ and *F* in Eqs. (16), we can write PEIA_Local_ and PEIA_Global_ in terms of the 3 parameters of the problem: the baseline accuracy *P*_*C*_, the fractional increment after errors *f* , and the fractional difference in accuracy across sessions *F* . Looking at the results in Supplementary Figure 6 (see also Figure 2 g in the main text), we see that, while the PEIA calculated locally within each session and then averaged is always positive and grows with *f* , the sign of the PEIA calculated globally depends on *F* and *f* . As the difference in accuracy between the sessions grows, there is a competition between the local increases in performance after an error, and the overall difference in performance across sessions. The larger *F* , the larger the range of values of *f* where the PEIA calculated globally is *negative*, meaning that overall performance after correct trials tends to be larger, while the local performance after correct trials is lower. The reason this happens is that when *F* is large, one session has overall high performance, and thus very few error trials (after which performance would be locally higher), while the other has overall low performance, and thus many more error trials. While performance is a bit higher after those (very prevalent) errors than after corrects in the same session, because overall performance in this session is low, the grand average of performance after errors is lower than after corrects.

## Supplementary Figures

**Supplementary Figure 1:**
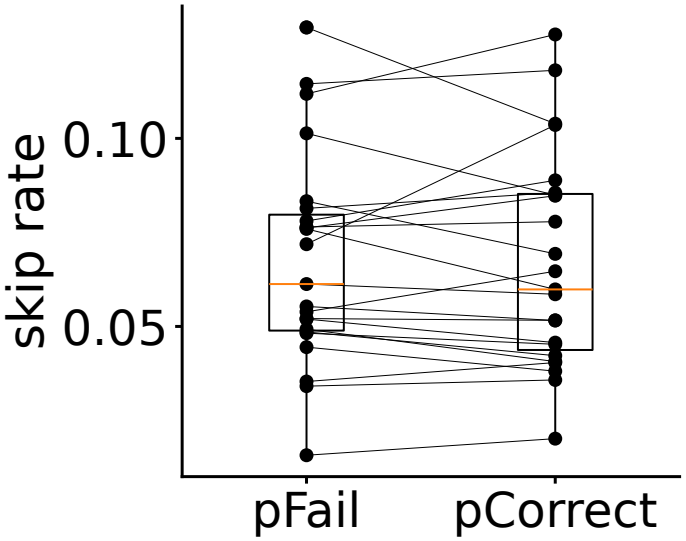
Errors do not increase the probability of not responding in the next trial. Skip rate (probability of missing the next trial) was low and not significantly different after correct or error trials; p *>* 0.05, signrank test. In this plot, each dot represents the mean skip probability for a single mouse across sessions.

**Supplementary Figure 2:**
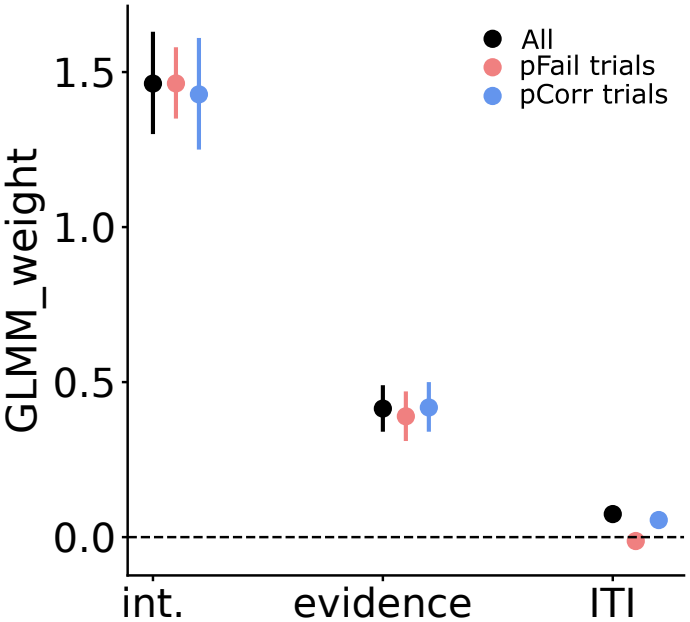
Effect of inter-trial interval (ITI) on accuracy in the next trial. GLMM predicitng accuracy but with only evidence strength and ITI as predictors. Dots and bars are mean and 94% credible intervals for the GLMM weights. In black the anaysis is done for all trials and the ITI predictor is z-scored globally. Longer ITIs are associated with higher accuracy (Mean = 0.074, 94% HDI [0.059, 0.089]). However, because errors are punished with a penalty time, ITI and the presence of reward are correlated. Thus, we run the analysis after errors (red) and after correct trials (blue) separately. After correct trials, longer ITIs are still associated with better performance (Mean = 0.055 , 94% HDI [0.039, 0.071]). After error trials ITI is no longer predictive of higher accuracy (Mean = -0.012 , 94% HDI [-0.039, 0.013]), presumably because the brief period after the previous trial where accuracy suffers is over (mean ITI after errors is 12.75 s).

**Supplementary Figure 3:**
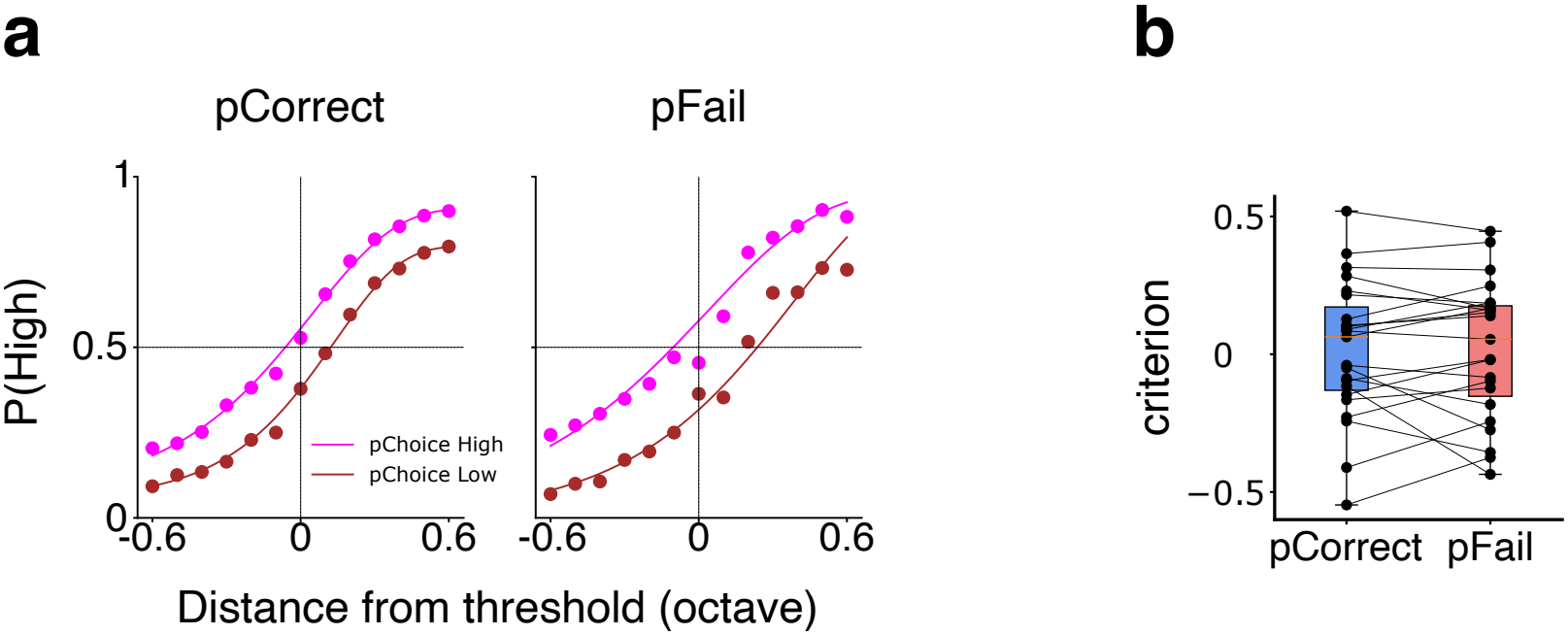
The tendency of the mice to repeat choices is weakly affected by previious outcome. **(a)** Psychometric curves fitted on data segregated by previous choice High (magenta) or Low (brown), depending of previous outcome being a correct (pCorrect) or error (pFail). Mice clearly still have a tendency to repeat choices after error trials. **(b)** Criterion across mice conditioned on previous outcome.

**Supplementary Figure 4:**
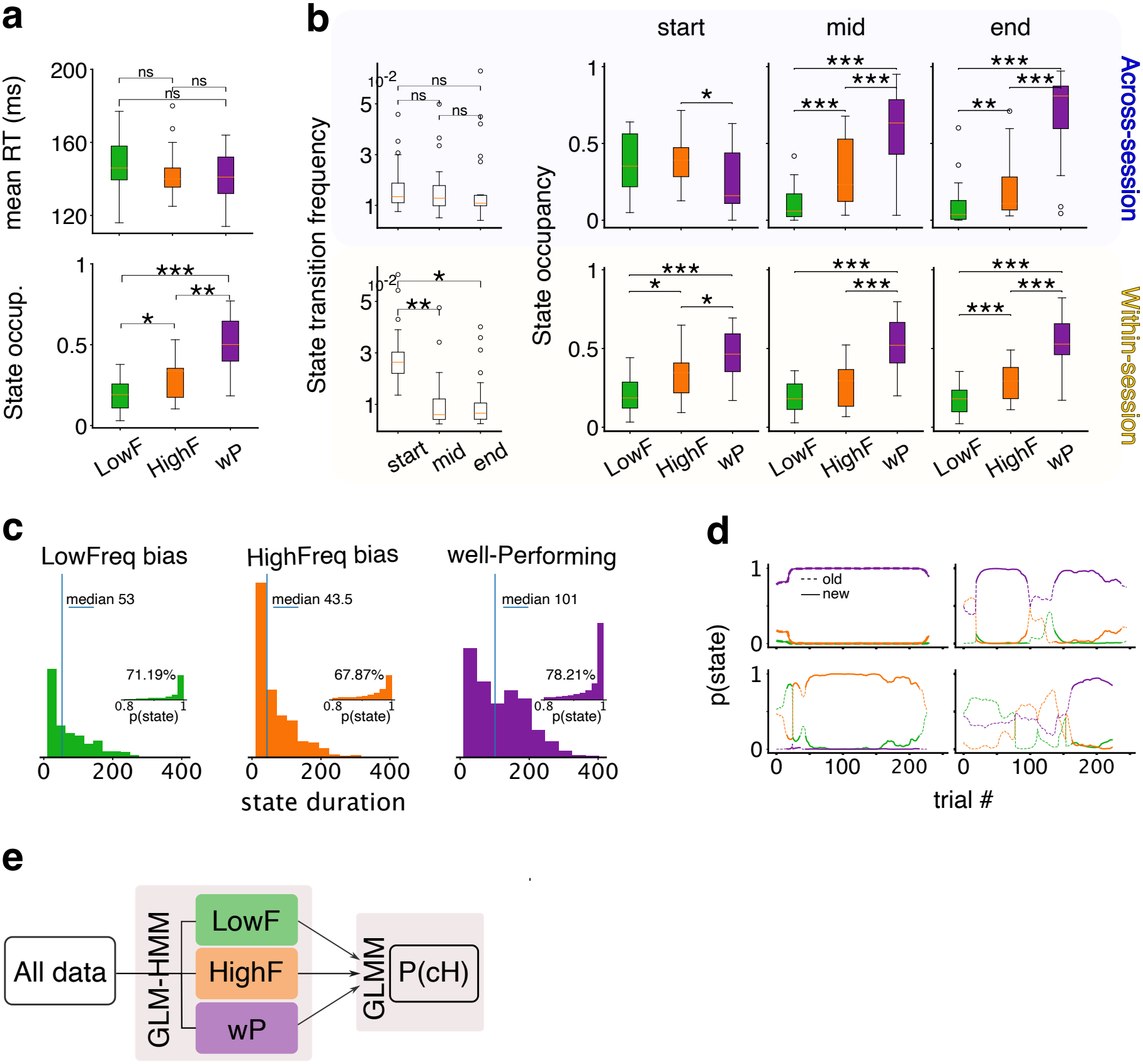
Characteristics of animals’ behavior in the 3-state GLM-HMM. **(a)** Top-Mean reaction time per state across mice. Bottom - The fraction of times an animal dwelled in a state over the total number of trials it performed (state occupancy), across mice. **(b)** Behavioral state dynamics as demonstrated via state transition frequency (Left) and occupancy (Right), with data for each animal being segregated longitudinally (Top) or within sessions (Bottom) to tertiles (termed start/mid/end epochs). **(c)** Histograms of the state duration across states (columns, color coded green - LowF, orange - HighF, purple - wP) that remained after filtering the data using the new inclusion criterion, the percentage values indicate the total number of trials per state compared to that of the original dataset. Inset - similar but the variable of interest is the posterior probability of each state. **(d)** Posterior state probabilities (pp) for 4 example sessions, from different animals. Thick lines indicate pp of trials passing the new inclusion criterion, dashed lines indicate pp of trials passing the old inclusion criterion. **(e)** Schematics of the data analysis pipeline.

**Supplementary Figure 5:**
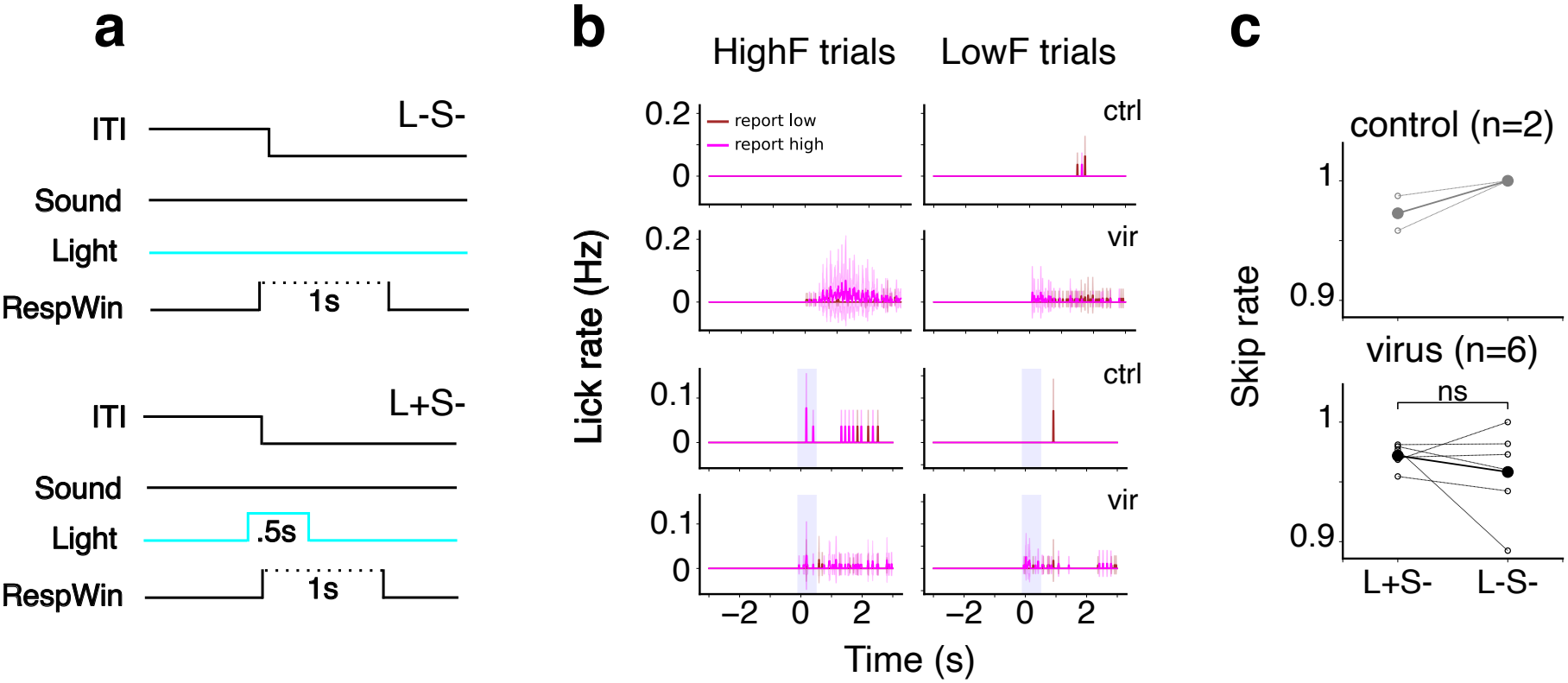
Behavior of the animals in the light-control trials. **a**. Top - Trial with no light nor sound stimuli (L-S-) to get an estimation of baseline licking of the animals. Bottom - Trial with light but no sound stimulus (L+S-) to probe animals’ sensitivity to light stimulus. **b**. Top - Average lick rate around sound onset separate for animal type (control - upper, virus - lower) and sound identity type (high frequency trials - left, low frequency trials - right) in L-S- trials. Bottom - similar but for L+S- trials. **c**. Top - Skip rate of control animals in L-S- and L+S- trials. Bottom - similar but for virus animals. Filled circles are means of means skip rates across animals, unfilled circles are means of the mean skip rates per session for each animal.

**Supplementary Figure 6:**
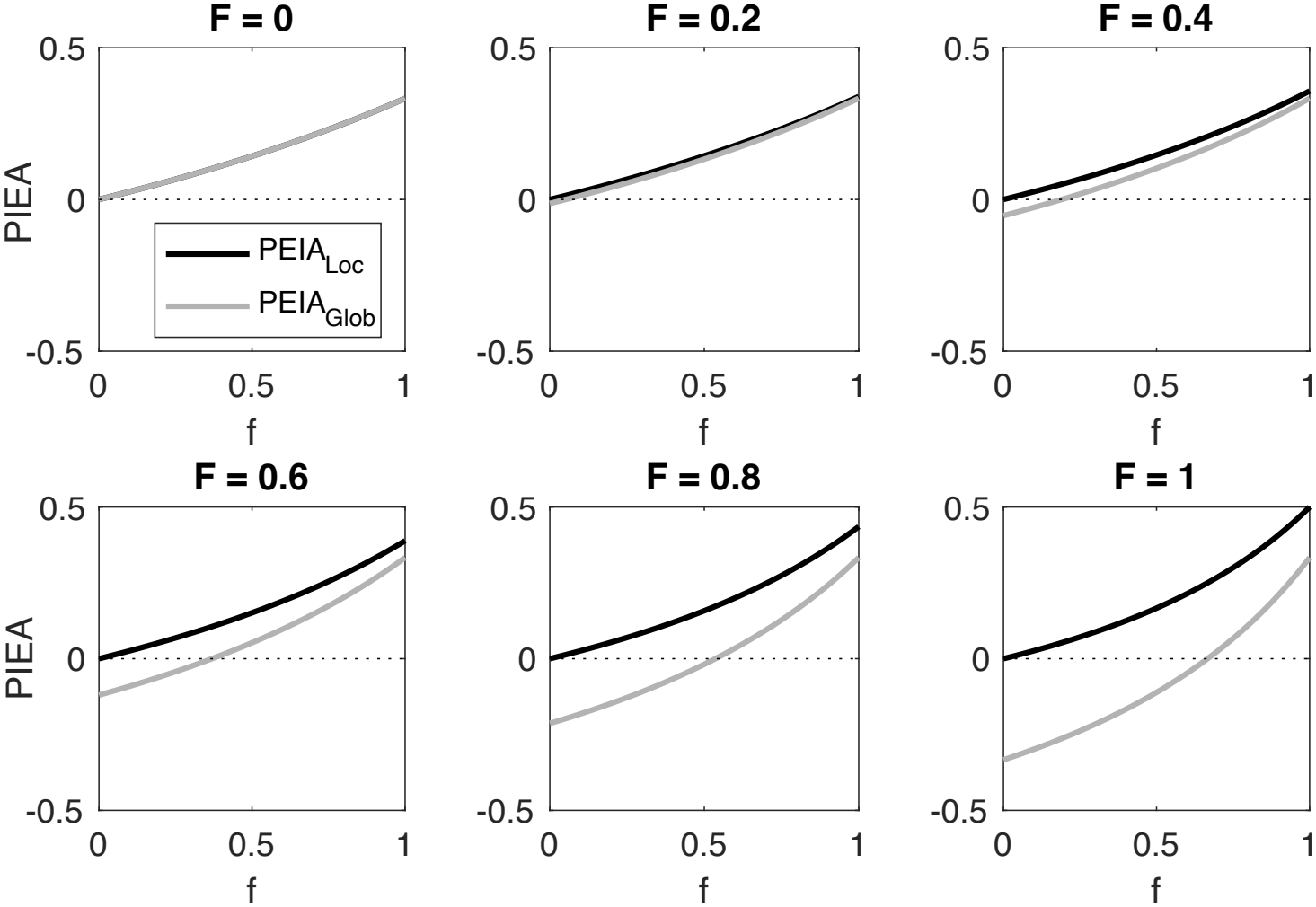
Post Error increase in accuracy in the simple model. Each pannels shows the PEIA_Local_ (black) and PEIA_Global_ (gray) as a function of the fractional increase in accuracy after errors *f* for a different value of the difference in accuracy in each of the two sessions quantified by the parameter *F* . In these plots the overall probability of correct is *P*_*C*_ = 0.75. Panels for *F* = 0, 0.4, 1 are showin in Figure 2 g.

## References

1. Behrens, T. E. J., Woolrich, M. W., Walton, M. E. & Rushworth, M. F. S. Learning the Value of Information in an Uncertain World. Nature Neuroscience. (2026) (2007).

2. Botvinick, M. M., Braver, T. S., Barch, D. M., Carter, C. S. & Cohen, J. D. Conflict Monitoring and Cognitive Control. Psychological Review 108, 624–652. issn: 1939-1471, 0033-295X. (2025) (2001).

3. Hester, R., Barre, N., Mattingley, J. B., Foxe, J. J. & Garavan, H. Avoiding Another Mistake: Error and Posterror Neural Activity Associated with Adaptive Posterror Behavior Change. Cognitive, Affective, & Behavioral Neuroscience 7, 317–326. issn: 1531-135X. (2025) (Dec. 2007).

4. Yeung, N. & Summerfield, C. Metacognition in Human Decision-Making: Confidence and Error Monitoring. Philosophical Transactions of the Royal Society B: Biological Sciences 367, 1310–1321. issn: 0962-8436. (2026) (May 2012).

5. Saleri Lunazzi, C., Thura, D. & Reynaud, A. J. Impact of Decision and Action Outcomes on Subsequent Decision and Action Behaviours in Humans. European Journal of Neuroscience 57, 1098–1113. issn: 0953-816X. (2026) (Apr. 2023).

6. Castiñeiras, J. R. & Renart, A. Control Limited Perceptual Decision Making Oct. 2024. (2025).

7. O’Sullivan, C., Weible, A. P. & Wehr, M. Auditory Cortex Contributes to Discrimination of Pure Tones. eneuro 6, ENEURO.0340–19.2019. issn: 2373-2822. (2025) (Sept. 2019).

8. Reato, D., Steinfeld, R., Tacão-Monteiro, A. & Renart, A. Response Outcome Gates the Effect of Spontaneous Cortical State Fluctuations on Perceptual Decisions. eLife 12 (eds Obleser, J. & Gold, J. I.) e81774. issn: 2050-084X. (2025) (May 2023).

9. Steinfeld, R., Tacão-Monteiro, A. & Renart, A. Differential Representation of Sensory Information and Behavioral Choice across Layers of the Mouse Auditory Cortex. Current Biology 34, 2200–2211.e6. issn: 0960-9822. (2026) (May 2024).

10. Uchida, N. & Mainen, Z. F. Speed and accuracy of olfactory discrimination in the rat. Nature neuroscience 6, 1224–1229 (2003).

11. Mendonça, A. G. et al. The Impact of Learning on Perceptual Decisions and Its Implication for Speed-Accuracy Tradeoffs. Nature Communications 11, 2757. issn: 2041-1723. (2026) (June 2020).

12. Lak, A. et al. Reinforcement biases subsequent perceptual decisions when confidence is low, a widespread behavioral phenomenon. Elife 9, e49834 (2020).

13. Pardo-Vazquez, J. L. et al. The Mechanistic Foundation of Weber’s Law. Nature Neuroscience 22, 1493–1502. issn: 1546-1726. (2025) (Sept. 2019).

14. Rabbitt, P. A. Errors and error correction in choice-response tasks. Journal of experimental psychology 71, 264 (1966).

15. Laming, D. R. J. Information theory of choice-reaction times. (1968).

16. Gehring, W. J. & Fencsik, D. E. Functions of the Medial Frontal Cortex in the Processing of Conflict and Errors. The Journal of Neuroscience 21, 9430–9437. issn: 1529-2401 (2001).

17. Debener, S. et al. Trial-by-Trial Coupling of Concurrent Electroencephalogram and Functional Magnetic Resonance Imaging Identifies the Dynamics of Performance Monitoring. Journal of Neuroscience 25, 11730–11737. issn: 0270-6474, 1529-2401. (2025) (Dec. 2005).

18. Jentzsch, I. & Dudschig, C. Short Article: Why Do We Slow down after an Error? Mechanisms Underlying the Effects of Posterror Slowing. Quarterly Journal of Experimental Psychology 62, 209–218. issn: 1747-0218. (2025) (Feb. 2009).

19. King, J. A., Korb, F. M., von Cramon, D. Y. & Ullsperger, M. Post-Error Behavioral Adjustments Are Facilitated by Activation and Suppression of Task-Relevant and Task-Irrelevant Information Processing. Journal of Neuroscience 30, 12759–12769. issn: 0270-6474, 1529-2401. (2025) (Sept. 2010).

20. Laming, D. Choice Reaction Performance Following an Error. Acta Psychologica 43, 199–224. issn: 0001-6918. (2025) (Jan. 1979).

21. Marco-Pallarés, J., Camara, E., Münte, T. F. & Rodríguez-Fornells, A. Neural Mechanisms Underlying Adaptive Actions after Slips. Journal of Cognitive Neuroscience 20, 1595–1610. issn: 0898-929X. (2025) (Sept. 2008).

22. Maier, M. E., Yeung, N. & Steinhauser, M. Error-Related Brain Activity and Adjustments of Selective Attention Following Errors. NeuroImage 56, 2339–2347. issn: 1053-8119. (2025) (June 2011).

23. Hajcak, G. & Simons, R. F. Oops!.. I Did It Again: An ERP and Behavioral Study of Double-Errors. Brain and Cognition 68, 15–21. issn: 0278-2626. (2025) (Oct. 2008).

24. Fiehler, K., Ullsperger, M. & Von Cramon, D. Y. Electrophysiological Correlates of Error Correction. Psychophysiology 42, 72–82. issn: 1469-8986. (2025) (2005).

25. Carp, J. & Compton, R. J. Alpha Power Is Influenced by Performance Errors. Psychophysiology 46, 336–343. issn: 1469-8986. (2025) (2009).

26. Danielmeier, C., Eichele, T., Forstmann, B. U., Tittgemeyer, M. & Ullsperger, M. Posterior Medial Frontal Cortex Activity Predicts Post-Error Adaptations in Task-Related Visual and Motor Areas. The Journal of Neuroscience: The Official Journal of the Society for Neuroscience 31, 1780–1789. issn: 1529-2401 (Feb. 2011).

27. Klein, T. A. et al. Neural Correlates of Error Awareness. NeuroImage 34, 1774–1781. issn: 1053-8119 (Feb. 2007).

28. Forster, S. E. & Cho, R. Y. Context Specificity of Post-Error and Post-Conflict Cognitive Control Adjustments. PLOS ONE 9, e90281. issn: 1932-6203. (2025) (Mar. 2014).

29. Notebaert, W. et al. Post-Error Slowing: An Orienting Account. Cognition 111, 275–279. issn: 0010-0277. (2025) (May 2009).

30. Hajcak, G., McDonald, N. & Simons, R. F. To Err Is Autonomic: Error-related Brain Potentials, ANS Activity, and Post-Error Compensatory Behavior. Psychophysiology 40, 895–903. issn: 1469-8986. (2025) (2003).

31. Pardo-Vazquez, J. L. & Acuña, C. Using Experience to Improve: How Errors Shape Behavior and Brain Activity in Monkeys. PeerJ 6, e5395. issn: 2167-8359. (2025) (July 2018).

32. Purcell, B. A. & Kiani, R. Neural Mechanisms of Post-error Adjustments of Decision Policy in Parietal Cortex. Neuron 89, 658–671. issn: 1097-4199 (Feb. 2016).

33. Norman, K. J. et al. Post-Error Recruitment of Frontal Sensory Cortical Projections Promotes Attention in Mice. Neuron 109, 1202–1213.e5. issn: 0896-6273. (2025) (Apr. 2021).

34. Bruinsma, B., Pattij, T. & Mansvelder, H. D. Prefrontal Cortical to Mediodorsal Thalamus Projection Neurons Regulate Posterror Adaptive Control of Behavior. eNeuro 9. issn: 2373-2822. (2025) (Nov. 2022).

35. Vanderwolf, C. H. An Odyssey Through the Brain, Behavior and the Mind isbn: 978-1-4419-5335-3 978-1-4757-3779-0. (2026) (Springer US, Boston, MA, 2003).

36. Steriade, M., Gloor, P., Llinás, R. R., Lopes da Silva, F. H. & Mesulam, M. .-. Basic Mechanisms of Cerebral Rhythmic Activities. Electroencephalography and Clinical Neurophysiology 76, 481–508. issn: 0013-4694. (2026) (Dec. 1990).

37. Renart, A. et al. The Asynchronous State in Cortical Circuits. Science (New York, N.Y.) 327, 587–590. issn: 0036-8075. (2026) (Jan. 2010).

38. Goard, M. & Dan, Y. Basal forebrain activation enhances cortical coding of natural scenes. Nature neuroscience 12, 1444–1449 (2009).

39. Marguet, S. L. & Harris, K. D. State-dependent representation of amplitude-modulated noise stimuli in rat auditory cortex. The Journal of neuroscience 31, 6414–6420 (2011).

40. Pachitariu, M., Lyamzin, D. R., Sahani, M. & Lesica, N. A. State-dependent population coding in primary auditory cortex. The Journal of Neuroscience 35, 2058–2073 (2015).

41. Kobak, D., Pardo-Vazquez, J. L., Valente, M., Machens, C. K. & Renart, A. State-dependent geometry of population activity in rat auditory cortex. Elife 8, e44526 (2019).

42. Bollu, T. et al. Cortex-Dependent Corrections as the Tongue Reaches for and Misses Targets. Nature 594, 82–87. issn: 0028-0836. (2025) (June 2021).

43. Salinas, E. & Stanford, T. R. The Countermanding Task Revisited: Fast Stimulus Detection Is a Key Determinant of Psychophysical Performance. Journal of Neuroscience 33, 5668–5685. issn: 0270-6474, 1529-2401. (2025) (Mar. 2013).

44. Buzzell, G. A., Beatty, P. J., Paquette, N. A., Roberts, D. M. & McDonald, C. G. Error-induced blindness: Error detection leads to impaired sensory processing and lower accuracy at short response–stimulus intervals. The Journal of Neuroscience 37, 2895–2903 (2017).

45. Beatty, P. J., Buzzell, G. A., Roberts, D. M. & McDonald, C. G. Speeded response errors and the error-related negativity modulate early sensory processing. NeuroImage 183, 112–120 (2018).

46. Steinhauser, M. & Andersen, S. K. Rapid Adaptive Adjustments of Selective Attention Following Errors Revealed by the Time Course of Steady-State Visual Evoked Potentials. NeuroImage 186, 83–92. issn: 1053-8119. (2025) (Feb. 2019).

47. Blyth, C. R. On Simpson’s Paradox and the Sure-Thing Principle. Journal of the American Statistical Association 67, 364–366. issn: 0162-1459. (2025) (June 1972).

48. Busse, L. et al. The Detection of Visual Contrast in the Behaving Mouse. Journal of Neuroscience 31, 11351–11361. issn: 0270-6474, 1529-2401. (2025) (Aug. 2011).

49. Ashwood, Z. C. et al. Mice Alternate between Discrete Strategies during Perceptual Decision-Making. Nature Neuroscience 25, 201–212. issn: 1546-1726. (2025) (Feb. 2022).

50. Fritsche, M. et al. Temporal regularities shape perceptual decisions and striatal dopamine signals. Nature Communications 15, 7093 (2024).

51. Lebedeva, A. et al. Dorsal prefrontal cortex drives perseverative behavior in mice. Nature Communications (2026).

52. Hermoso-Mendizabal, A. et al. Response Outcomes Gate the Impact of Expectations on Perceptual Decisions. Nature Communications 11, 1057. issn: 2041-1723. (2025) (Feb. 2020).

53. Bolkan, S. S. et al. Opponent Control of Behavior by Dorsomedial Striatal Pathways Depends on Task Demands and Internal State. Nature Neuroscience 25, 345–357. issn: 1546-1726. (2025) (Mar. 2022).

54. Cazettes, F. et al. A Reservoir of Foraging Decision Variables in the Mouse Brain. Nature Neuroscience 26, 840–849. issn: 1546-1726. (2026) (May 2023).

55. Hulsey, D., Zumwalt, K., Mazzucato, L., McCormick, D. A. & Jaramillo, S. Decision-Making Dynamics Are Predicted by Arousal and Uninstructed Movements. Cell Reports 43. issn: 2211-1247. (2025) (Feb. 2024).

56. Yin, C. et al. Spontaneous Movements and Their Relationship to Neural Activity Fluctuate with Latent Engagement States. Neuron 113, 3048–3063.e5. issn: 08966273. (2025) (Sept. 2025).

57. Slonina, Z. A., Poole, K. C. & Bizley, J. K. What Can We Learn from Inactivation Studies? Lessons from Auditory Cortex. Trends in Neurosciences 45, 64–77. issn: 0166-2236, 1878-108X. (2025) (Jan. 2022).

58. Gimenez, T. L., Lorenc, M. & Jaramillo, S. Adaptive Categorization of Sound Frequency Does Not Require the Auditory Cortex in Rats. Journal of Neurophysiology 114, 1137–1145. issn: 1522-1598 (Aug. 2015).

59. Ceballo, S., Piwkowska, Z., Bourg, J., Daret, A. & Bathellier, B. Targeted Cortical Manipulation of Auditory Perception. Neuron 104, 1168–1179.e5. issn: 0896-6273. (2025) (Dec. 2019).

60. De, A., El-Shamayleh, Y. & Horwitz, G. D. Fast and Reversible Neural Inactivation in Macaque Cortex by Optogenetic Stimulation of GABAergic Neurons. eLife 9 (eds Gold, J. I., Schmid, M., Schmid, M., Vanduffel, W. & Sheinberg, D.) e52658. issn: 2050-084X. (2025) (May 2020).

61. Steinmetz, N. A. et al. Neuropixels 2.0: A Miniaturized High-Density Probe for Stable, Long-Term Brain Recordings. Science 372, eabf4588. (2026) (Apr. 2021).

62. Luis-Islas, J., Luna, M., Floran, B. & Gutierrez, R. Optoception: Perception of Optogenetic Brain Perturbations. eNeuro 9, ENEURO.0216–22.2022. issn: 2373-2822. (2026) (June 2022).

63. Hackett, T. A., Barkat, T. R., O’Brien, B. M. J., Hensch, T. K. & Polley, D. B. Linking Topography to Tonotopy in the Mouse Auditory Thalamocortical Circuit. Journal of Neuroscience 31, 2983–2995. issn: 0270-6474, 1529-2401. (2026) (Feb. 2011).

64. Tsukano, H. et al. Reconsidering Tonotopic Maps in the Auditory Cortex and Lemniscal Auditory Thalamus in Mice. Frontiers in Neural Circuits 11. issn: 1662-5110. (2026) (Feb. 2017).

65. Dutilh, G. et al. How to Measure Post-Error Slowing: A Confound and a Simple Solution. Journal of Mathematical Psychology 56, 208–216. issn: 0022-2496. (2025) (June 2012).

66. Derrfuss, J., Danielmeier, C., Klein, T. A., Fischer, A. G. & Ullsperger, M. Unbiased Post-Error Slowing in Interference Tasks: A Confound and a Simple Solution. Behavior Research Methods 54, 1416–1427. issn: 1554-3528. (2025) (June 2022).

67. Ullsperger, M. & Danielmeier, C. Reducing speed and sight: how adaptive is post-error slowing? Neuron 89, 430–432 (2016).

68. Ashwood, Z., Jha, A. & Pillow, J. W. Dynamic Inverse Reinforcement Learning for Characterizing Animal Behavior. Advances in Neural Information Processing Systems 35, 29663–29676. (2025) (Dec. 2022).

69. Zhu, Z. & Kuchibhotla, K. V. Performance errors during rodent learning reflect a dynamic choice strategy. Current Biology 34, 2107–2117 (2024).

70. Danielmeier, C. et al. Acetylcholine mediates behavioral and neural post-error control. Current Biology 25, 1461–1468 (2015).

71. Krall, R. F. et al. Primary Auditory Cortex Is Necessary for the Acquisition and Expression of Categorical Behavior. Current Biology 35, 4061–4074.e4. issn: 0960-9822. (2025) (Sept. 2025).

72. Jacobs, E. A., Steinmetz, N. A., Peters, A. J., Carandini, M. & Harris, K. D. Cortical state fluctuations during sensory decision making. Current Biology 30, 4944–4955 (2020).

73. Countermanding, C. D. S. Performance Monitoring by the Anterior Cingulate. science 1087847, 302 (2003).

74. Narayanan, N. S. & Laubach, M. Neuronal correlates of post-error slowing in the rat dorsomedial prefrontal cortex. Journal of neurophysiology 100, 520–525 (2008).

75. Fu, Z. et al. Single-neuron correlates of error monitoring and post-error adjustments in human medial frontal cortex. Neuron 101, 165–177 (2019).

76. Zhao, M. et al. Whole-Brain Direct Inputs to and Axonal Projections from Excitatory and Inhibitory Neurons in the Mouse Primary Auditory Area: M. Zhao et al.: Whole-brain Cell-type-specific Connectivity of the Mouse AUDp. Neuroscience bulletin 38, 576–590 (2022).

77. Köse-Özkan, B., Özkan, M., Günęs, Y. C., Algın, O. & Çavdar, S. Primary and nonprimary auditory cortex connectivity with brain regions involved in cognitive and emotional processing: in mouse and human. Hearing Research, 109538 (2026).

78. Pi, H.-J. et al. Cortical interneurons that specialize in disinhibitory control. Nature 503, 521–524 (2013).

79. Szadai, Z. et al. Cortex-wide response mode of VIP-expressing inhibitory neurons by reward and punishment. Elife 11, e78815 (2022).

80. Brosch, M., Selezneva, E. & Scheich, H. Representation of reward feedback in primate auditory cortex. Frontiers in systems neuroscience 5, 5 (2011).

81. Levy, S. et al. Cell-type-specific outcome representation in the primary motor cortex. Neuron 107, 954–971 (2020).

82. Yu, Y. et al. A primary auditory cortex-anterior cingulate cortex circuit underlying cross-modal visceral pain modulation. Nature Communications 17, 2352 (2026).

83. Sivula, T., Magnusson, M., Matamoros, A. A. & Vehtari, A. Uncertainty in Bayesian Leave-One-Out Cross-Validation Based Model Comparison. 2008.10296 [cs.LG]. https://arxiv.org/abs/2008.10296 (2020).

84. McElreath, R. Statistical Rethinking: A Bayesian Course with Examples in R and Stan isbn: 978-1-315-37249-5 (Chapman and Hall/CRC, New York, Jan. 2018).

85. Schütt, H. H., Harmeling, S., Macke, J. H. & Wichmann, F. A. Painfree and Accurate Bayesian Estimation of Psychometric Functions for (Potentially) Overdispersed Data. Vision Research 122, 105–123. issn: 0042-6989. (2025) (May 2016).

86. Zito, T., Künstle, D.-E., Aguilar, G., Berkes, P. & Schwetlick, L. Psignifit 4.3 Zenodo. Jan. 2025. (2025).

